# Micro-ER-phagy attenuates IRE1 signaling and prevents ER stress-induced cell death

**DOI:** 10.64898/2026.12.08.772414

**Authors:** Tsan-Wen Lu, Jing Wang, Thomas G. Laughlin, Maria Burdyniuk, Advait Subramanian, Rukmini Mukherjee, Yuwei Liu, Chari M. Noddings, Nico Stuurman, Nathaniel Talledge, Robert M Stroud, Mauro Costa-Mattioli, Adam Frost, Peter Walter

## Abstract

Cell fate is governed by endoplasmic reticulum (ER) homeostasis. When unfolded proteins overwhelm capacity, the ER stress sensor IRE1 activates and oligomerizes into foci. While decades of research have largely focused on IRE1 activation mechanisms, how this signaling is terminated remains elusive, despite signal attenuation being critical for cell survival. We unveil ITEP (IRE1-Targeted ER-phagy), which terminates IRE1 activation by rerouting IRE1 turnover from constitutive proteasomal degradation to ESCRT-dependent micro-ER-phagy. Driven by ER stress-induced ubiquitylation, IRE1 recruits ESCRT-0•TSG101 for endolysosomal targeting and destruction. Using *in situ* cryo-electron tomography and cryo-volume scanning electron microscopy, we reveal the architecture of IRE1 foci and track their fate. Disrupting ITEP causes sustained IRE1 signaling and persistent foci, ultimately leading to cell death. Thus, ITEP safeguards proteostasis and cell survival.

**One-sentence summary:** ITEP (IRE1-<u>T</u>argeted <u>E</u>R-<u>p</u>hagy) terminates IRE1 signaling to restore homeostasis and promote cell survival.

## Introduction

The endoplasmic reticulum (ER) is a central hub for protein folding, assembly, and quality control (*1*). When the influx of nascent polypeptides exceeds the ER folding capacity, a state termed ER stress occurs, triggering the unfolded protein response (UPR) to restore cellular homeostasis (*1*). In eukaryotes, the most conserved UPR sensor is IRE1, a transmembrane protein comprising a lumenal domain that detects unfolded proteins and a cytosolic bifunctional kinase/RNase domain (*1*). Upon activation, IRE1 back-to-back dimers associate into tetramers forming face-to-face contacts that enable *trans*-autophosphorylation and enzymatic activation, driving higher-order oligomerization into macroscopic foci (Fig. 1A) (*2*). These assemblies drive the unconventional splicing of *XBP1* mRNA and the degradation of a subset of other mRNAs through Regulated IRE1-Dependent Decay (RIDD) (*1*, *3*).

**Figure 1.**
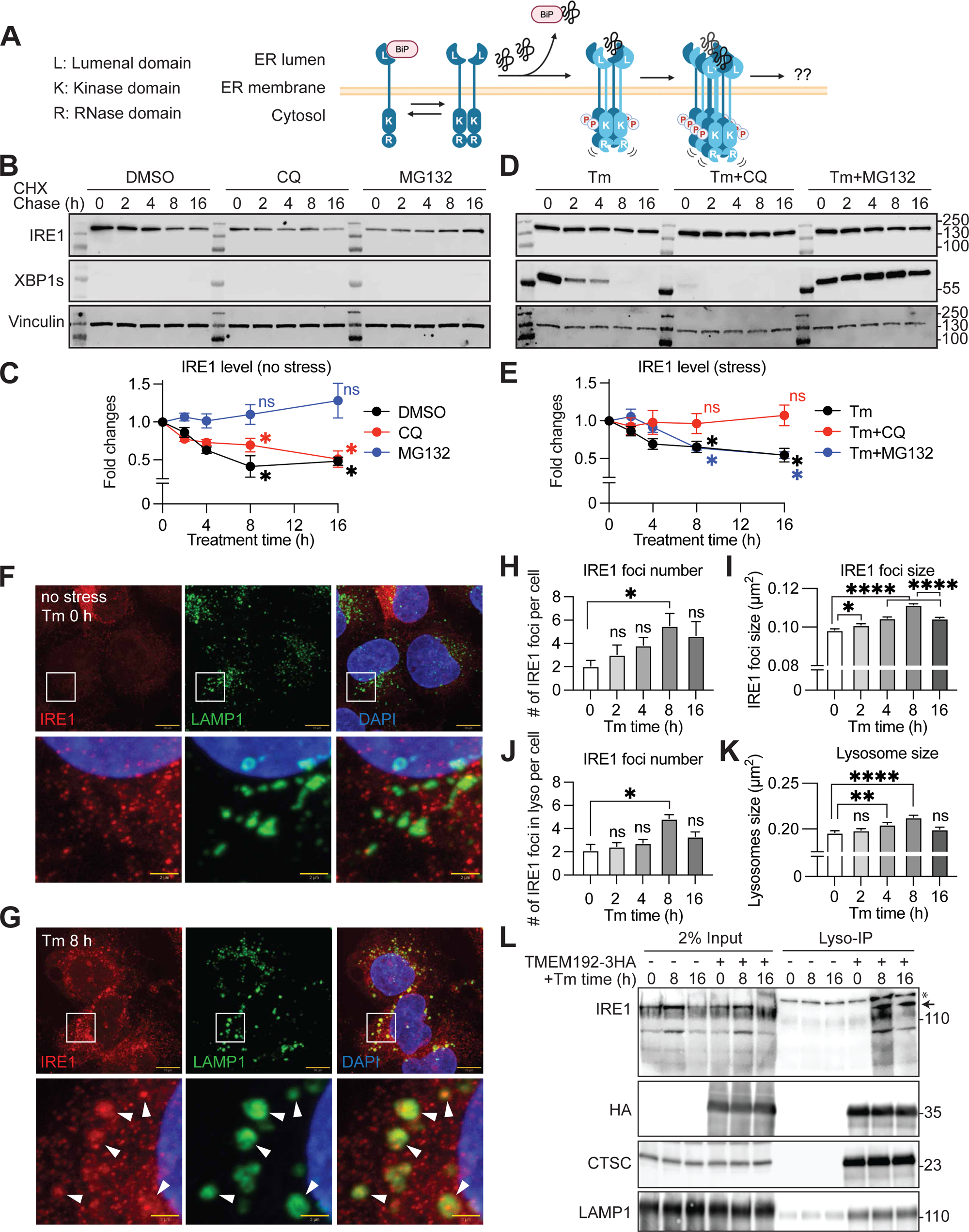
ER stress redirects IRE1 degradation to the lysosomal pathway. (A) Molecular mechanism of ER stress-induced IRE1 activation and oligomerization. Accumulation of unfolded proteins within the ER lumen triggers the dissociation of BiP and direct recognition of unfolded proteins by the IRE1 lumenal domain. This lumenal engagement drives initial IRE1 oligomerization. During this oligomerization process, back-to-back IRE1 kinase/RNase domain dimers associate via face-to-face contacts to enable *trans*-autophosphorylation and enzymatic activation, driving assembly into higher-order oligomers and macroscopic foci. Upon resolution of ER stress, the oligomeric scaffold disassembles, returning IRE1 to its basal inactive monomeric state. (B) Under basal, non-stressed conditions, endogenous IRE1 is degraded through the proteasomal pathway. Cycloheximide (CHX) was added to chase IRE1 levels at the indicated time points (0, 2, 4, 8, and 16 h) in the presence or absence of the proteasome inhibitor MG132 or the lysosome inhibitor chloroquine (CQ). (C) Quantification and comparison of IRE1 levels under basal, non-stressed conditions from (B). (Error bars indicate SEM from n=4 independent experiments) (D) ER stress induces endogenous IRE1 degradation switch from proteasomal to lysosomal pathway. Cells were first subjected to tunicamycin (Tm) to induce ER stress for 4 hours before the addition of CHX to chase IRE1 levels in the presence or absence of the proteasome inhibitor MG132 or the lysosome inhibitor chloroquine (CQ). (E) Quantification and comparison of IRE1 levels under ER stress from (D). (Error bars indicate SEM from n=4 independent experiments) (F) Absence of IRE1 and lysosome co-localization in non-stressed cells. Immunofluorescence images showing endogenous IRE1-HaloTag labeled with JFX650 dye before fixation. Under homeostatic, non-stressed conditions, the IRE1 signal displays no significant co-localization with LAMP1-positive lysosomes. Scale bars: 10 μm (top) and 2 μm (bottom). (G) Lysosomal encapsulation of endogenous IRE1 foci after 8 hours of ER stress. Immunofluorescence visualization of endogenous IRE1-HaloTag sequentially labeled with JFX650 before and after 8 hours of Tm treatment. IRE1 forms foci that are encapsulated inside LAMP1-positive lysosomes. Scale bars: 10 μm (top) and 2 μm (bottom). (H) Quantification of endogenous IRE1 foci number under 0, 2, 4, 8, and 16 h of ER stress treatment. (Error bars indicate SEM from n=3 independent experiments, each with 3 technical replicates.) (I) Quantification of endogenous IRE1 foci size under 0, 2, 4, 8, and 16 h of ER stress treatment. (Error bars indicate SEM from n=3 independent experiments, each with 3 technical replicates.) (J) Quantification of endogenous IRE1 foci number inside lysosomes under 0, 2, 4, 8, and 16 h of ER stress treatment. (Error bars indicate SEM from n=3 independent experiments, each with 3 technical replicates.) (K) Quantification of lysosome size under 0, 2, 4, 8, and 16 h of ER stress treatment. (Error bars indicate SEM from n=3 independent experiments.) (L) Lysosome immunoprecipitation (Lyso-IP) reveals that IRE1 is enriched under ER stress, but not in a basal (non-stressed) condition. Immunoblot analysis of isolated lysosomal fractions from cells stably expressing TMEM192-3HA, subjected to Lyso-IP via anti-HA magnetic beads under basal or ER-stressed conditions. Endogenous IRE1 is enriched within the lysosomal fraction exclusively upon ER stress induction, whereas it remains undetectable under non-stressed conditions. (Asterisk: non-specific bands; arrow: endogenous IRE1)

While the molecular mechanisms governing IRE1 activation and its downstream signal propagation have been extensively characterized (*1*, *4*, *5*), the processes that terminate its activity remain elusive. Attenuation of IRE1 signaling dictates life-and-death cell fate: transient IRE1 activation promotes cell survival (*6*), whereas sustained or “chronic” IRE1 activity triggers cell death and is observed in diverse pathologies (*7*), including neurodegeneration, autoimmune diseases, metabolic disorders, and cancers (*6*, *8*, *9*). This dichotomy lies at the heart of the classic UPR dilemma: how cells transition from adaptive survival to apoptotic signaling during unresolvable ER stress. Whereas transient UPR activation restores proteostasis and promotes cell survival, excessive and sustained activation triggers cell death. Previous models suggested that IRE1 signaling is terminated through dephosphorylation and monomerization as stress subsides (*10*, *11*).

Here, we demonstrate that IRE1 signaling is terminated through a specialized ER specific autophagy (ER-phagy) pathway. Utilizing *in situ* cryo-correlative light and electron microscopy (cryo-CLEM), cryo-volume scanning electron microscopy (cryo-volume SEM), and cryo-electron tomography (cryo-ET), we reveal that active IRE1 molecules organize into two-start helical strands within narrow ER-derived anastomosing tubules. We show that IRE1 is cleared from the ER via ESCRT-dependent micro-ER-phagy under ER stress. We termed this pathway ITEP (IRE1-<u>T</u>argeted <u>E</u>R-<u>P</u>hagy). ITEP is triggered by stress-induced ubiquitylation of IRE1, which recruits the ESCRT components HGS and TSG101 to drive the direct sequestration of IRE1 into late-endosomes/lysosomes.

Disruption of the ITEP “off-switch” prevents the resolution of IRE1 filaments, leading to sustained UPR signaling and significantly reduced cell viability under stress. Our findings reveal that the cell regulates the duration of the ER stress response not just through enzymatic deactivation, but through the physical clearance of UPR sensors. We propose that this pathway concurrently facilitates the removal of associated unfolded protein aggregates and the reduction of stress-expanded ER membranes. This coordinated “organelle resetting” prevents the transition from adaptive to apoptotic UPR signaling, identifying micro-ER-phagy as a critical checkpoint for cell survival.

## Results

### ER stress triggers a switch in IRE1 degradation from the proteasome to the lysosome

To investigate the turnover mechanisms of IRE1 under basal and ER-stressed conditions, we first treated cells with cycloheximide (CHX, 100 µg/mL) to block *de novo* protein synthesis and then monitored the abundance of IRE1 over time by immunoblotting. Under basal conditions, IRE1 level steadily declined ∼2-fold over a 16-hour time course, confirming its constitutive degradation (Fig. 1B). To determine whether this basal degradation relies on the proteasome or the lysosome, we contrasted the effects of the proteasome inhibitor, MG132, and the lysosome inhibitor, chloroquine (CQ). While CQ treatment had negligible effect on IRE1 stability compared to the DMSO control, MG132 stabilized IRE1 levels throughout the 16-hour time course (Fig. 1B, 1C, and S1B). These data are consistent with previous reports suggesting IRE1 turnover via ER-Associated protein Degradation (ERAD) (*12*), which ubiquitylates and then delivers ER proteins to the proteasome.

We next examined IRE1 degradation under ER stress conditions induced by tunicamycin (Tm, 5 μg/mL), an inhibitor of N-linked glycosylation (Fig. 1D and S1B). Following 4 hours (h) of Tm treatment, CHX was added to monitor IRE1 degradation rate. Surprisingly, while IRE1 turnover persisted under ER stress, CQ inhibited ER stress-induced IRE1 degradation, whereas MG132 had no effect (Fig. 1D, 1E, and S1C). Thus, ER stress triggers a fundamental switch in the IRE1 turnover pathway, shifting from proteasomal degradation during baseline conditions to lysosome-dependent route upon ER stress (Fig. 1D, 1E, and S1C). Consistent with previous reports, XBP1s, active transcription factor translated from IRE1-spliced *XBP1* mRNA under UPR conditions, exhibited a short half-life and its degradation was blocked by MG132 (*13*, *14*). This confirms that the proteasomal degradation machinery remains functional under conditions where IRE1 clearance is no longer sensitive to MG132 (Fig. 1D). These findings demonstrate that ER stress selectively reroutes IRE1 degradation from the proteasomal to the lysosomal pathway.

To complement our biochemical data, we next visualized IRE1 localization using fluorescence light microscopy. For these experiments, we tagged the C-terminus of IRE1 at its endogenous genomic locus with HaloTag (IRE1-Halo) ensuring expression at physiological levels (*2*). We labeled IRE1-Halo with fluorescent dyes and examined its localization at different time points after Tm treatment. Under basal conditions, IRE1 displayed a diffuse ER pattern (Fig. 1F). However, upon ER stress induction (Tm 8 hours), IRE1 reorganized into foci (Fig. 1G). The number of these IRE1 foci and their size increased over time before declining by 16 hours (Fig. 1H and 1I), consistent with a biphasic response of (i) UPR activation, followed by (ii) attenuation.

Interestingly, time-course imaging revealed that after 8 hours of Tm treatment, the IRE1 foci co-localized with lysosomes (Fig. 1G and 1J). Quantitative immunofluorescence analysis confirmed that IRE1 foci were encapsulated within the LAMP1-positive compartment late-endosomes/lysosomes (Fig. 1G). In contrast, after 4 hours of ER stress, IRE1 foci were in proximity to lysosomes but not yet internalized within LAMP1-positive late-endosomes/lysosomes (Fig. S1A). By 16 hours of ER stress, the number of late-endosome/lysosome-associated IRE1 foci returned to basal levels, consistent with their eventual degradation (Fig. 1J). The volume of late-endosomes and lysosomes also expanded under ER stress and returned to the baseline by 16 hours of Tm treatment (Fig. 1F, 1G, and 1K). The expansion of lysosome size suggests that, upon ER stress, lysosomes swell to accommodate more cargo destined for degradation and then return to their normal size and state once the stress is resolved (*15*).

To provide further independent confirmation for the lysosomal targeting of IRE1, we performed lysosome immunoprecipitation (Lyso-IP) in cells stably expressing C-terminal 3xHA-tagged TMEM192, a surface marker of late-endosome/lysosome compartments (Fig. 1L) (*16*). In brief, after 7 or 15 hours of Tm-induced ER stress, we treated cells for 1 hour with CQ to prevent intralumenal degradation. We then collected and disrupted the cells, subjected the homogenates to immunoprecipitation with anti-HA beads to affinity-isolate lysosomes, and finally probed for the presence of IRE1 in the isolated late-endosomes/lysosomes fractions by immunoblotting with anti-IRE1 antibodies.

First, to verify meaningful enrichment of the isolated late-endosomes/lysosomes fractions, we probed the fractions for the presence of the lysosome markers LAMP1 and Cathepsin C (CTSC) and assessed the absence of contaminating organelles with markers, including Lamin A/C (nucleus), GM130 (Golgi apparatus), and ATP5A (mitochondria) (Fig. 1L and S1D). Cells expressing 3xHA-tagged TMEM192 yielded strong enrichment of late-endosomes/lysosomes, whereas those lacking the expressed affinity handle did not (Fig. 1L and S1D).

Second, we confirmed the integrity of isolated organelles by the retention of lysosome lumenal CTSC, and the lysosome membrane protein, LAMP1, in the Lyso-IP fractions (Fig. 1L and S1D). While IRE1 was undetectable in Lyso-IP fractions under basal conditions, it significantly enriched in lysosomes following 8 or 16 hours of ER stress. Furthermore, we detected lower molecular weight bands reactive with the IRE1 antibody in those fractions, likely representing proteolytic IRE1 cleavage produced within lysosomes. Interestingly, the ER marker Sec61β was also enriched in the late-endosomes/lysosomes fractions isolated from ER-stressed cells, suggesting that ER-specific autophagy (ER-phagy) was induced when the cells were challenged with ER stress (Fig. S1D) (*17*, *18*).

Together, the CHX-chase assays presented here—inhibitor-sensitivity of the degradation response, cell imaging, and Lyso-IP data—converge on the notion that ER stress-induced IRE1 oligomerization drives a mechanistically distinct shift in IRE1 turnover, rerouting it from a baseline ERAD-mediated proteasomal degradation into a lysosome-dependent pathway, likely involving ER-phagy (*18*).

### Lysosome inhibition under ER stress prevents resolution of IRE1 foci and sustains IRE1 activity

To elucidate how ER stress-induced lysosomal degradation of IRE1 modulates its activity, we assessed IRE1 phosphorylation (at S724) and *XBP1* mRNA splicing in the presence or absence of ER stress and lysosomal inhibition. Because CQ can potentially confound results by inhibiting protein synthesis (*19–21*), monitoring XBP1s protein levels could not provide an accurate measure of IRE1 activity under lysosome inhibition. Therefore, we focused on IRE1 phosphorylation and *XBP1* mRNA splicing as more direct readouts of IRE1 activity. Under Tm treatment alone, IRE1 phosphorylation level peaked at 2 to 4 hours of treatment (Fig. 2A and 2B), as did *XBP1* mRNA splicing (Fig. 2C and 2D), and subsequently returned to baseline by 16 hours of treatment. In sharp contrast, Tm co-treatment with CQ led to sustained elevation in both phosphorylated IRE1 level and *XBP1* mRNA splicing, failing to undergo the typical attenuation observed in cells not treated with CQ (Fig. 2A-D). CQ treatment alone had no effect on IRE1 phosphorylation or XBP1s levels (Fig. 2A-D), indicating that CQ itself does not activate IRE1.

**Figure 2.**
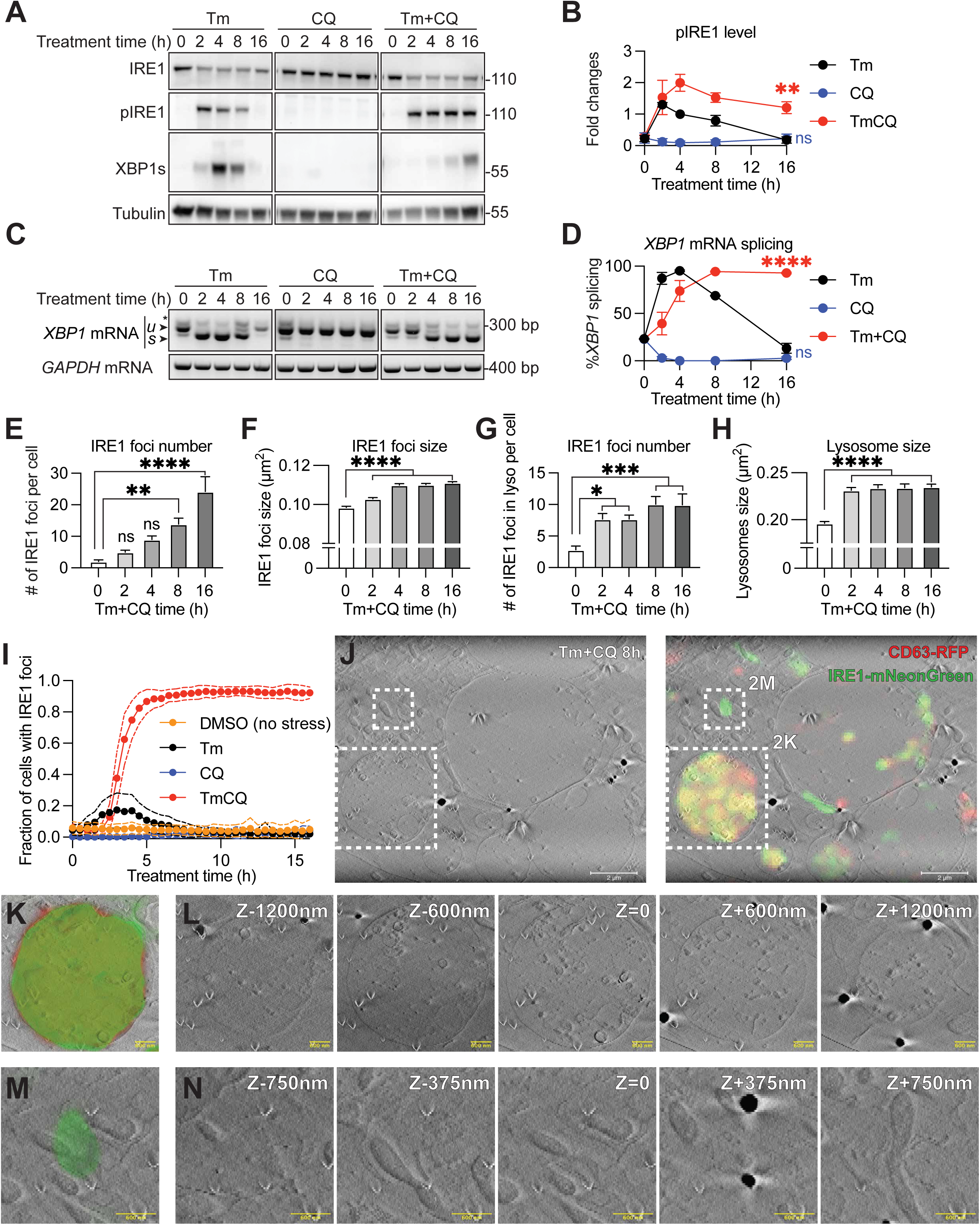
Lysosomal function is essential for attenuating IRE1 signaling and resolving its foci. (A) Time-course monitoring of endogenous IRE1 phosphorylation and XBP1s induction. Cells were treated with Tm, CQ, or a combination of both (Tm+CQ) for 0, 2, 4, 8, and 16 h. IRE1 phosphorylation and XBP1s levels were analyzed to evaluate the kinetics of IRE1 activity. (B) Quantification of endogenous IRE1 phosphorylation from (A). (Error bars indicate SD from n=3 independent experiments) (C) Time-course monitoring of *XBP1* mRNA splicing in cells expressing endogenous IRE1. Cells were treated with Tm, CQ, or a combination of both (Tm+CQ) for 0, 2, 4, 8, and 16 h. IRE1 activity was evaluated by measuring spliced (s) and unspliced (u) *XBP1* mRNA transcripts via reverse transcriptase PCR. (hybrid - marked as *, see Methods) (D) Quantification of *XBP1* splicing from (C). (Error bars indicate SD from n=3 independent experiments) (E) Quantification of endogenous IRE1 foci number during Tm and CQ co-treatment. (Error bars indicate SEM from n=3 independent experiments, each with 3 technical replicates.) (F) Time-course quantification of endogenous IRE1 foci size during Tm and CQ co-treatment. The size of IRE1 foci increases over time. Unlike Tm treatment alone led to foci resolution by 16 h, co-treatment prevents this decline, leaving the foci size at 16 h unaltered compared to the 8 h peak. (Error bars indicate SEM from n=3 independent experiments, each with 3 technical replicates.) (G) Quantification of endogenous IRE1 foci number in lysosome during Tm and CQ co-treatment. (Error bars indicate SEM from n=3 independent experiments, each with 3 technical replicates.) (H) Quantification of lysosome size during Tm and CQ co-treatment. (Error bars indicate SEM from n=3 independent experiments, each with 3 technical replicates.) (I) Live-cell imaging analysis of IRE1-mNeonGreen foci formation. Under Tm treatment, IRE1-mNeonGreen foci peak (∼20% of cells) at ∼3.5 h and resolve over time, returning to baseline by 16 h. However, lysosomal inhibition under ER stress (Tm+CQ) results in more than 90% of cells forming stable and unresolvable IRE1 foci. Neither CQ alone nor the vehicle control induces foci formation. (Error bars indicate SD from n=3 independent experiments.) (J) Cryo-volume scanning electron microscopy (cryo-volume SEM) of IRE1 foci and lysosomal structures upon 8 h of co-treatment with Tm and CQ. Left: Cryo-volume SEM image of a representative cell co-expressing IRE1-mNeonGreen and the late-endosome/lysosome marker CD63-RFP. Cells were imaged after 8 h of Tm and CQ co-treatment to visualize the ultrastructure of IRE1 foci. Right: The cryo-volume SEM image is precisely registered with the cryo-fluorescence channels to identify the ultrastructure of IRE1 foci. These correlated images reveal two distinct spatial populations of IRE1 foci: one population co-localizes with the late-endosome/lysosome marker CD63-RFP (K)(L), while the other exhibits only green fluorescence and lacks CD63-RFP signals (M)(N). Scale bars: 2 μm. (K) High-magnification view of correlated SEM and fluorescence images upon 8 h of Tm and CQ co-treatment. The zoom-in panel illustrates an IRE1 focus that co-localizes with the CD63-RFP marker. Scale bar: 600 nm. (L) Sequential 3D SEM slices from (K). Serial sections of the IRE1 focus reveal its detailed underlying late-endosome/lysosome membrane ultrastructure. Scale bars: 600 nm. (M) High-magnification view of correlated SEM and fluorescence images upon 8 h of Tm and CQ co-treatment. The zoom-in panel illustrates an IRE1 focus lacking CD63-RFP signals. Scale bar: 600 nm. (N) Sequential 3D SEM slices from (M). Serial sections of the IRE1 focus demonstrate a unique density; however, its ultrastructure remains unresolvable due to the resolution limit of volume SEM. Scale bars: 600 nm.

Lysosome inhibition by CQ induced a marked change on IRE1 foci formation. Unlike Tm treatment alone, when cells are co-treated with Tm and CQ, IRE1 foci display different dynamics and properties (Fig. 2E-H). First, the lysosome size increased and plateaued between 4 to 8 hours (Fig. 2H), indicating CQ alkalinized the lysosome, generating osmolytes that swell the organelle (*15*, *22*). Second, IRE1 foci number and size continued to increase through the 8-hour mark and remained elevated without resolution at 16 hours (Fig. 2E and 2F). Notably, because these unresolved foci could not be degraded, unlike Tm treatment alone, they remained encapsulated within lysosomes even after 16 hours of co-treatment (Fig. 2G, S2A, and S2B). Together, these results suggest that lysosome functions are indispensable for the resolution of IRE1 foci and the subsequent attenuation of its signaling activity under ER stress.

We next utilized IRE1 knockout (KO) cells stably integrated with a doxicycline (DOX)-inducible IRE1-mNeonGreen gene at an exogenous genomic locus (*23*). This overexpression system was developed to overcome the limitations of imaging endogenous IRE1-Halo with fluorescent dyes, where long-term live-cell imaging is severely challenged by weak signals and photobleaching. Upon induction with 0.5 µg/mL DOX, the IRE1-mNeonGreen fusion protein was overexpressed 16.5-fold compared to IRE1-Halo expressed from its endogenous locus (Fig. S2C). To test whether overexpression alters IRE1 regulation, we examined its activity under lysosomal inhibition. While CQ treatment alone induced slow *XBP1* mRNA splicing in overexpressing cells (Fig. S3A, S3B), this response was absent in cells expressing endogenous IRE1 (Fig. 2C). We reasoned that IRE1 overexpression sensitizes cells to CQ by inhibiting protein synthesis, thereby triggering translocon engagement surveillance (TRES) as we recently described (*24*). Importantly, co-treatment with CQ and Tm sustained *XBP1* mRNA splicing across both endogenous and overexpressed models (Fig. 2C, S3A, and S3B).

Next, we employed the IRE1-mNeonGreen system for live-cell imaging to investigate the role of lysosomal function in regulating the dynamics and fate of IRE1 foci. Strikingly, under ER stress lysosome inhibition by CQ caused a profound phenotype: nearly 90% of cells developed non-resolvable, persistent foci (Fig. 2I). By comparison, Tm treatment alone induced foci in only 20% of cells, peaking at 3.5 hours post-ER stress and resolving by 16 hours, whereas CQ alone (Fig. 2I)—like the TRES inducers Sec61-IN-1 and rocaglamide A (RocA) (Fig. S3C) (*24*)—failed to trigger foci formation.

The inducible overexpression system allowed us to track IRE1 levels without CHX chase, thereby allowing us to further characterize IRE1 turnover. Under Tm-induced ER stress, IRE1 protein levels declined over a 16-hour time course (Fig. S3D, S3E). In contrast, treatment with CQ, RocA, or Sec61-IN-1 alone over 16 hours did not lead to degradation (Fig. S3F, S3G). While all three compounds activate overexpressed IRE1 through TRES, RocA and Sec61-IN-1 do so while leaving lysosomal function intact—yet IRE1 levels remain unchanged or increase without forming foci. Furthermore, co-treatment with CQ and Tm led to marked IRE1 accumulation driven by concurrent lysosomal inhibition and TRES (Fig. S3F, S3G). Indeed, previous studies show that foci assembly is essential for ER stress-induced IRE1 attenuation: when IRE1 (I642G) was chemically activated by 1NM-PP1—a condition that does not induce foci assembly—IRE1 signaling fails to attenuate (*6*, *9*), in sharp contrast to wild-type IRE1 activated by Tm, which attenuates over time (*25*). Together, these findings demonstrate that foci assembly is a prerequisite for the lysosomal degradation of IRE1 and the subsequent attenuation of ER stress signaling. These results confirmed that lysosome-dependent attenuation is a conserved mechanism operating in both endogenous and overexpression contexts, validating our model for live-cell imaging and *in situ* cryo-ET studies.

### Lysosome inhibition under ER stress traps oligomeric IRE1 in ER-reshaping helical filaments

To define the ultrastructural architecture of these IRE1 assemblies *in situ*, we combined cryo-correlative light and electron microscopy (cryo-CLEM) with cryo-volume scanning electron microscopy (cryo-volume SEM), a technique that images sequential nanoscale layers of vitrified cells to generate complete three-dimensional architectural reconstructions of lysosomes, ER membranes, and IRE1 foci. To this end, we employed U2OS cells expressing IRE1-mNeonGreen and a late-endosomes/lysosomes marker, CD63-RFP, to monitor IRE1 foci and lysosomes simultaneously. Lipid droplets staining (Lipi-Blue) and cellular/grdis intrinsic features from reflection images were used as a fiducial marker for light and electron microscopy correlation (*26*, *27*). Following 8 hours of Tm and CQ co-treatment and lipid droplet staining, cells were vitrified by plunge-freezing to preserve their native ultrastructure.

To identify the ultrastructural context of IRE1 foci, we first characterized cells by cryo-fluorescence microscopy to register the 3D coordinates of IRE1 foci, late endosomes/lysosomes, and lipid droplets. Next, we applied cryo-focused ion beam (cryo-FIB) milling—using a focused beam of high-energy ions to precisely ablate nanoscale thin layers from the vitrified cell blocks with minimal beam-induced damage—in conjunction with cryo-scanning electron microscopy (cryo-SEM), which images freshly exposed surfaces with a rastered electron beam at cryogenic temperatures to acquire continuous serial volumetric images. This iterative milling and imaging process was continued through the entire cell volume. Finally, the SEM datasets were reconstructed and correlated with the 3D fluorescence maps using lipid droplets as a reference to precisely localize IRE1 foci within the cellular architecture.

The cryo-SEM volumes revealed two distinct spatial populations of IRE1 foci (Fig. 2J). The first population co-localized with the late-endosomes/lysosomes marker, CD63-RFP (Fig. 2K and 2L). High-resolution SEM imaging of these regions confirmed that IRE1 clusters were sequestered within organelles exhibiting classic lysosomal/endosomal ultrastructure, characterized by the presence of numerous intralumenal vesicles (Fig. 2K and 2L). In contrast, the second population of IRE1 foci contained green fluorescence only and did not colocalize with CD63-RFP red fluorescence signals (Fig. 2M and 2N). Ultrastructural analysis via cryo-SEM revealed that these foci were not sequestered within late-endosomes or lysosomes; instead, at the resolution limits of cryo-SEM, they resided within cellular regions apparently devoid of organelles or other morphological features (Fig. 2M and 2N).

To obtain higher resolution details of the IRE1 foci that did not colocalize with late-endosomes/lysosomes, we combined *in situ* tomography with cryo-CLEM. We used fluorescence imaging under cryogenic conditions to localize IRE1 foci, followed by cryo-FIB milling to generate ∼200 nm-thick cell lamellae. We ascertained that the lamellae contained IRE1 foci by post-milling cryo-fluorescent microscopy of the lamellae (Fig. 3A) and then proceeded to cryo-electron tomography (cryo-ET) data acquisition.

**Figure 3.**
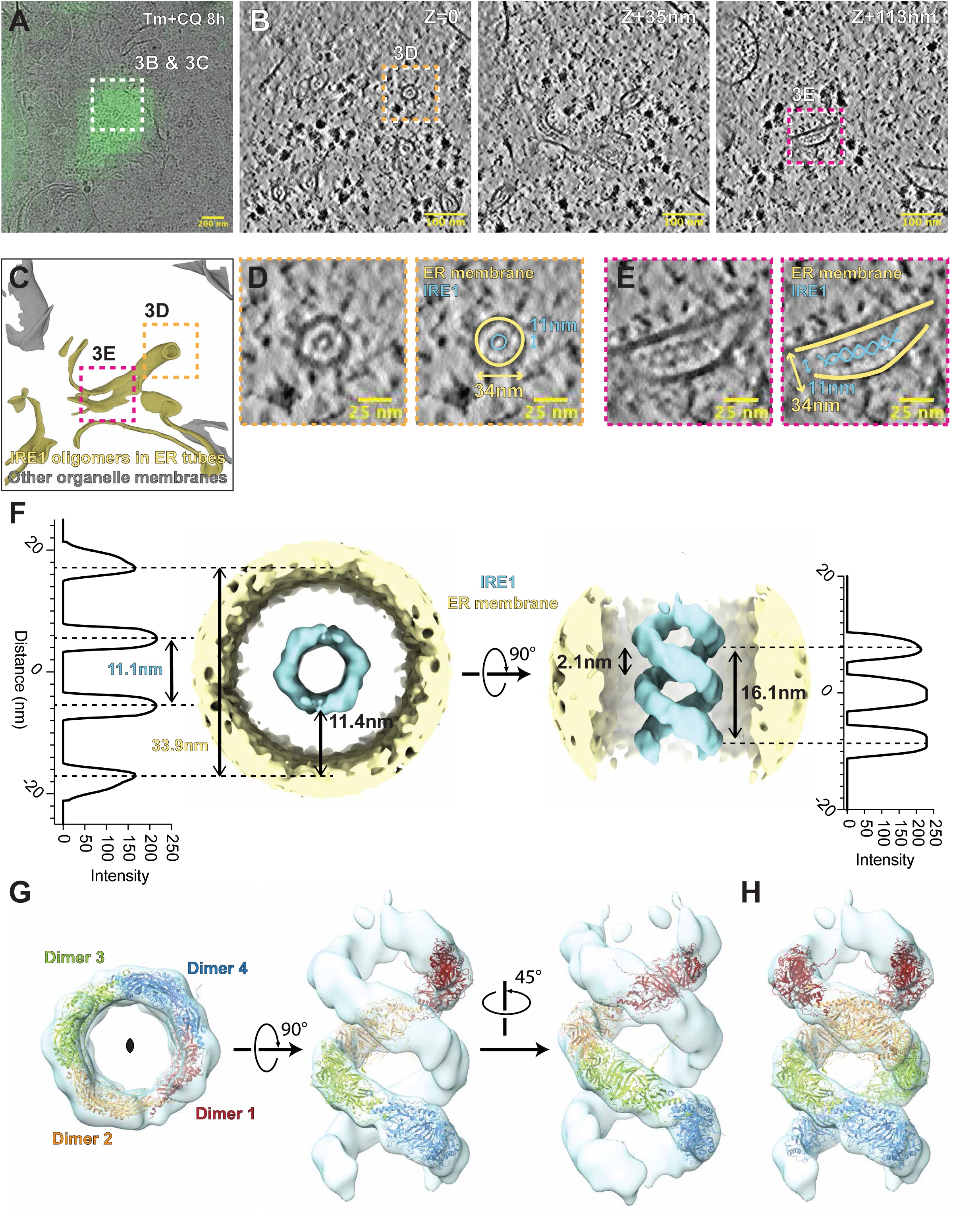
In situ cryo-ET reveals the high-order oligomeric structure of the IRE1 lumenal domain upon ER stress induction and lysosomal inhibition. (A) Correlative cryo-TEM and fluorescence imaging upon 8 h of Tm and CQ co-treatment. The cryo-TEM image is precisely registered with cryo-fluorescence channels to identify the ultrastructural location of an IRE1 focus devoid of CD63-RFP signals. Scale bar: 200 nm. (B) Serial tomographic slices of the IRE1 focus from (A). Serial tomographic sections of the non-lysosomal IRE1 focus reveal tangled and elongated narrow membrane tubes with extra internal density. The reconstructed volume demonstrates both the cross-sectional view (D) (highlighted in orange) and side view (E) (highlighted in pink) of the tubes. Scale bars: 100 nm. (C) 3D membrane segmentation from the reconstructed tomogram in (B). The membrane segmented in yellow forms tangled and elongated narrow tubes that are morphologically distinct from the surrounding membranes segmented in gray. (D) High-magnification cross-sectional view of the membrane tube from (B). The narrow membrane tubule has a measured diameter of 34 nm. The internal density within the lumen likely corresponds to IRE1 oligomers, which arrange into a helical architecture with a width of around 11 nm. Scale bars: 25 nm. (E) High-magnification side view of the membrane tube from (B). The narrow membrane tubule has a measured diameter of 34 nm. The internal density within the lumen likely corresponds to IRE1 oligomers, which arrange into a two-start helix with a width of around 11 nm. Scale bars: 25 nm. (F) Sub-tomogram average of the IRE1 helix within membrane tubes. The density map from cells co-treated with Tm and CQ reveals a two-start helix (blue) enclosed by a membrane tube (yellow). The diameter of the tube measures 33.9 nm, and the width of the internal helix is 11.1 nm. The helix is precisely centered within the tube, maintaining a distance of 11.4 nm from the helix edge to the membrane wall. The two individual strands exhibit a fixed spacing of 2.1 nm, forming a two-start double helix with a helical pitch of 16.1 nm. (G) Model building of the IRE1 structures into the two-start helical density. Structural models of the tetrameric IRE1 lumenal domain generated by AlphaFold 3 were employed for rigid-body docking into the reconstructed tomographic density. Subsequently, MD simulation-assisted molecular docking and relaxation via ISOLDE were utilized to improve the fit into the density. Within each helical strand, 4 IRE1 lumenal domain dimers could be precisely accommodated within the density map. (H) The two-start helical structure of the IRE1 lumenal domains. Following C2 symmetry expansion, the density map clearly resolves 8 IRE1 lumenal domain dimers within 1 helical turn, with 4 dimers accommodated in each strand.

We examined IRE1 foci 8 hours after cells were challenged with ER stress in combination with lysosome inhibition by CQ (Fig. 3A) when IRE1 foci numbers plateaued (Fig. 2I). By correlating the fluorescent IRE1 foci signals with the 3D tomograms and subsequently segmenting the reconstructions, we identified elongated and entangled, narrow membrane tubes (34 nm diameter) (Fig. 3B and 3C), in which the bounding membrane was continuous with ribosome-bound ER membranes (Fig. S4A). Detailed 3D analysis enabled clear visualization of these 34 nm-wide tubes in both cross-sectional and longitudinal (side) views (Fig. 3D and 3E). In cross section, the narrow ER tubes revealed an additional, distinct electron density that formed an inner tube (Fig. 3D). Longitudinally, these internal densities resolved into a double-stranded, helical structure (Fig. 3E). This architecture comprised a 34 nm-wide ER membrane tube enclosing an internal two-start helix. This structure was consistently observed across all tomograms, strongly suggesting that these lumenal densities represent high-order oligomers of the IRE1 lumenal domains, similar to those we described previously under early ER stress (Tm 2 hours) (*28*). Together, these findings demonstrate that IRE1 molecules remain within the ER, where their assembly into higher-order oligomers structurally reshapes the ER membranes into narrow tubules.

To resolve the molecular architecture of IRE1 oligomers at higher resolution, we performed subtomogram averaging. We traced IRE1 filaments across 4 independent tomograms containing IRE1 foci, focusing specifically on densities within narrow ER tubes. Subvolumes were first extracted and subjected to iterative cycles of 3D alignment, averaging, and classification. After removing duplicate particles and low-quality subtomograms, we used a final dataset of approximately 770 retained subtomograms to reconstruct the 3D structure of the IRE1 filament (Fig. S4B).

Our reconstructed IRE1 filament structure density revealed that IRE1 assembles into a two-start helical filament characterized by C2 symmetry (Fig. 3F). The map shows two intertwined strands forming helices with consistent spacing; the fixed inter-helical distance of 2.1 nm suggests interactions between the two intertwined strands (Fig. 3F). Supporting this, we observed continuous density connecting the two intertwined strands at lower contour thresholds (Fig. S5A). The intertwined two-start helices have an overall diameter of 11.1 nm and a pitch of 16.1 nm (Fig. 3F). The IRE1 double-helix is encapsulated within highly curved, narrow ER membrane tubes with a diameter of approximately 33.9 nm (Fig. 3F). Within these tubes, the IRE1 filaments are centrally positioned, maintaining a uniform distance of 11.4 nm from the center of the ER membrane bilayer (Fig. 3F). We did not observe defined density for the linkers connecting the lumenal domains to the transmembrane domains, suggesting that these regions are predominantly disordered (Fig. 3F).

We further compared our subtomogram averaging reconstruction with previously reported structures of IRE1 filaments captured during the early time point of ER stress treatment (2 hours) (Fig. S5B and S5C) (*28*). Both density maps exhibit nearly identical architectures, characterized by intertwined two-start helices with conserved filament widths and inter-helical spacing (Fig. S5B and S5C). The structural congruence between early-stage signaling foci and the clusters accumulated under lysosomal inhibition suggests that inhibition did not alter the fundamental assembly of the filament but rather prevented IRE1 attenuation by lysosomal degradation.

Although the current resolution precludes *de novo* atomic modeling, the new experimental map contains additional structural features when compared with the previously reported map to warrant reinterpretation (Fig. S5B and S5C) (*28*). To this end, we used AlphaFold3 to predict the structure of the IRE1 lumenal domain tetramer and docked the predicted assemblies into the density, revealing a high-order architecture consistent with our observed helical parameters (Fig. 3G and 3H). This tetramer served as a high-confidence building block for a revised filament model, which is based on two critical supporting features: First, the AlphaFold3-predicted tetramer incorporates two known oligomerization interfaces (Fig. S5D), both validated by site-directed mutagenesis (K121Y and 359WLLI362-to-GSGS) which completely abolished the formation of higher-order IRE1 foci (*4*, *25*). Second, the intrinsic curvature of this tetramer model provided a remarkably precise fit within the experimental density of the subtomogram averaged map (Fig. S5E, S5F, and S5G). These combined features allowed us to reconstruct a two-start helix with high confidence (map-model cross-correlation = 0.8095, see Methods). In contrast to a previous model that accommodated nine IRE1 lumenal domain monomers per turn (*28*), docking two AlphaFold3-predicted tetramers into one of the intertwined helices revealed sufficient density for four lumenal domain dimers per turn—amounting to eight lumenal domains in total across both helices (Fig. 3G, 3H). Notably, unlike in previous models, the putative peptide-binding groove faces of the IRE1 lumenal domain dimers (*4*)—previously proposed to face outward—face in the opposite direction, i.e., towards the filament’s interior in our new model (Fig. 3H, S5E, S5F, and S5G).

To further test whether unfolded proteins directly nucleate foci assembly, we examined the IRE1 (Y161A) mutant, which carries a substitution within the putative peptide-binding groove of the lumenal domain (Fig. S6A). This mutant has been shown to be defective in sensing unfolded protein accumulation while remaining responsive to lipid bilayer stress (*29*). Consistent with a direct requirement for unfolded protein binding, IRE1 (Y161A) failed to form foci even when cells were co-treated with Tm and CQ (Fig. S6B). These results indicate that unfolded proteins are physically incorporated into IRE1 foci (*30*) and, together with our structural model, suggest that unfolded polypeptide chains reside along the central axis of the IRE1 lumenal domain helices.

### IRE1 foci localize to late-endosomal/lysosomal compartments at late timepoints of ER stress

To investigate the fate of IRE1 clusters, cryo-volume SEM was performed on cells subjected to prolonged (8 hours) ER stress. Utilizing the same cryo-CLEM approach—tracking IRE1-mNeonGreen alongside the lysosomal marker CD63-RFP and staining lipid droplets for correlation—we observed a significant shift in foci distribution (Fig. 4A). Cells at 8 hours post-ER stress exhibited a single population of IRE1 foci that were exclusively sequestered within CD63-positive late-endosomes and lysosomes (Fig. 4B and 4C), unlike the dual populations seen in the Tm and CQ co-treatment (Fig. 2J-N).

**Figure 4.**
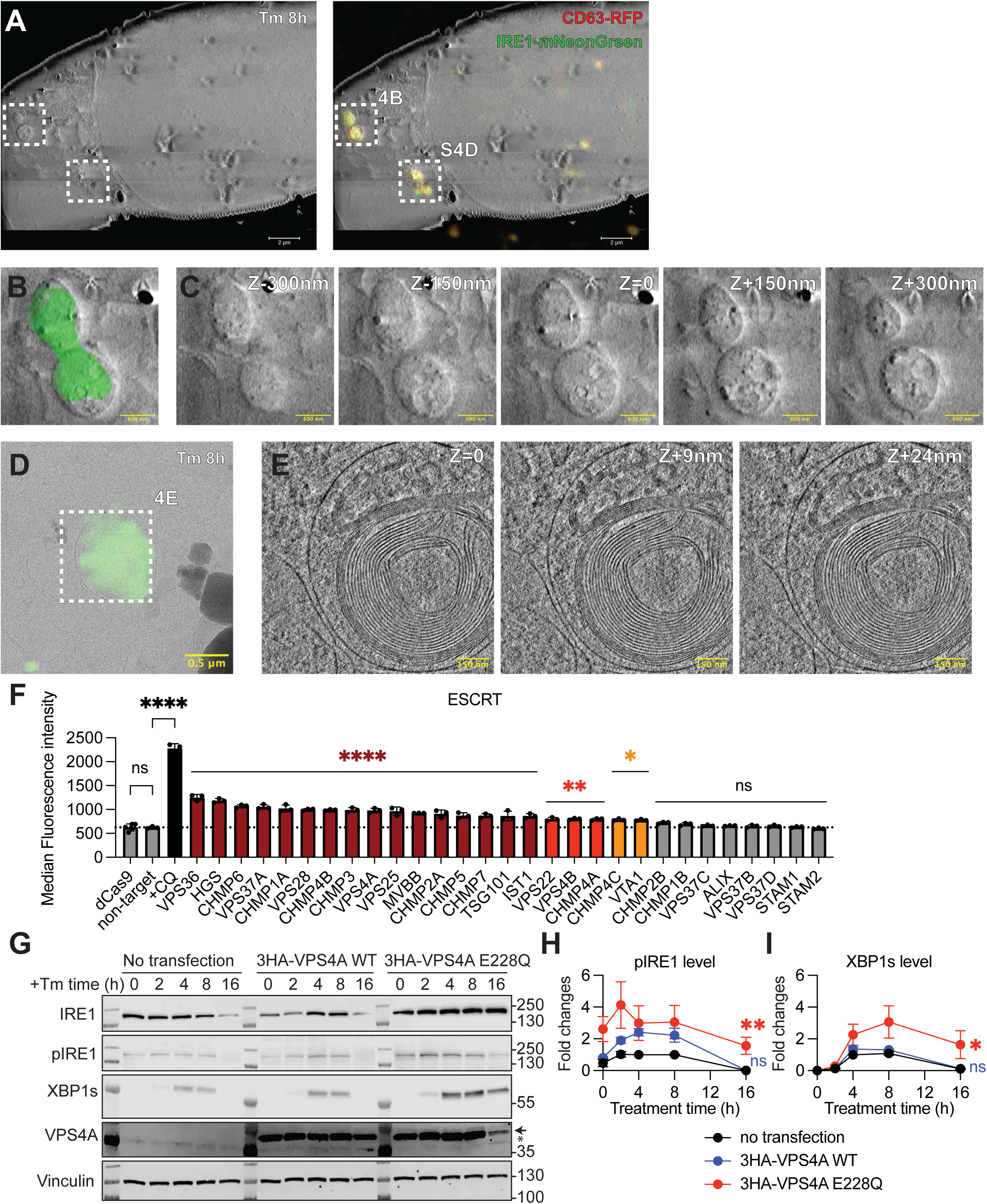
Ultrastructural and genetic identification of ESCRT-dependent micro-ER-phagy in IRE1 clearance. (A) Cryo-volume SEM of IRE1 foci and lysosomal structures upon 8 h of Tm treatment. Left: Cryo-volume SEM image of a representative cell co-expressing IRE1-mNeonGreen and the late-endosome/lysosome marker CD63-RFP. Cells were imaged after 8 h of Tm treatment to visualize the ultrastructure of IRE1 foci. Right: The cryo-volume SEM image is precisely registered with the cryo-fluorescence channels to identify the ultrastructure of IRE1 foci. The images revealed that IRE1 foci co-localize with the late-endosome/lysosome marker CD63-RFP. Scale bars: 2 μm. (B) High-magnification view of correlated SEM and fluorescence images upon 8 h of Tm treatment. The zoom-in panel illustrates an IRE1 focus that co-localizes with the CD63-RFP marker. Scale bar: 600 nm. (C) Sequential 3D SEM slices from (B). Serial sections of the IRE1 focus reveal its detailed underlying late-endosome/lysosome membrane ultrastructure. Scale bars: 600 nm. (D) Correlative cryo-TEM and fluorescence imaging upon 8 h of Tm treatment. The cryo-TEM image is precisely registered with cryo-fluorescence channels to identify the ultrastructural location of an IRE1 focus co-localizing with a lysosome-like structure. Scale bar: 500 nm. (E) Serial tomographic slices of the IRE1 focus from (D). These sequential sections reveal the co-localization of the IRE1 focus with a single-membrane, lysosome-like structure containing intraluminal membrane whorls. Scale bar: 150 nm. (F) Comparison of median IRE1-mNeonGreen fluorescence intensity upon KD of micro-ER-phagy-related or ESCRT genes. Key genes mediating micro-ER-phagy or belonging to the ESCRT machinery were systematically silenced using the dCas9-KRAB CRISPRi approach. Following a 16 h Tm treatment, IRE1-mNeonGreen levels under each KD condition were evaluated against non-targeting (non-target) guide and dCas9-only (dCas9) controls with the same treatment. Non-targeting guide cells co-treated with Tm and CQ for 16 h served as the positive control (+CQ). While the positive control (+CQ) exhibited a highly significant accumulation of IRE1-mNeonGreen, knockdown of several ESCRT genes showed a significant fluorescence increase compared to the non-targeting guide condition. The candidate genes were then ranked based on the level of IRE1-mNeonGreen accumulation. P-values were calculated using a two-tailed Student’s t-test against the non-targeting guide control group. (Error bars indicate SD from n=3 independent experiments) (ns: not significant; **** p<0.0001; *** p<0.001; ** p<0.01; * p<0.05). (G) Time-course analysis of IRE1 activity attenuation through micro-ER-phagy. Cells exogenously expressing IRE1-mNeonGreen were treated with Tm for 0, 2, 4, 8, and 16 h. To inhibit micro-ER-phagy, a dominant-negative VPS4A mutant (E228Q) was expressed, with WT VPS4A overexpression and non-transfected conditions serving as controls. IRE1 activity attenuation was monitored via its phosphorylation status and XBP1s induction. Disrupting micro-ER-phagy inhibited IRE1 activity attenuation. (Asterisk: endogenous VPS4A; arrow: overexpressed HA-VPS4A). (H) Quantification of IRE1 phosphorylation levels from (G). (Error bars indicate SD from n=3 independent experiments) (I) Quantification of XBP1s induction levels from (G). (Error bars indicate SD from n=3 independent experiments)

To gain a better structural understanding of these foci, we analyzed them by *in situ* tomography and cryo-CLEM (Fig. 4D and 4E). Our cryo-tomograms revealed that fluorescently marked IRE1 foci overlaid with single membrane-bounded compartments containing densely packed membrane whorls, suggestive of lysosomal autophagy (Fig. 4E). Unlike conventional autophagosomes (*31*), which typically feature a double membrane structure encapsulating cargos, the late endosome-like compartment exhibited a single bounding membrane. Notably, compartments containing extensive membrane whorls were previously suggested to arise by a process termed micro-ER-phagy (rather than a conventional macro-autophagy) (*32*), in which ER membranes become progressively engulfed in late-endosomes/lysosomes. Importantly, we observed several similar endosome-like compartments with membrane whorl structure in the same lamella (Fig. S7A and S7B), yet not all of them co-localized with IRE1 foci (Fig. S7C, white arrows), validating that the observed foci were indeed mNeonGreen-dependent and not due to an autofluorescence artefact (Fig. S8).

### The ESCRT machinery targets IRE1 to micro-ER-phagy

Given the essential role of ER-phagy in attenuating IRE1 activity and promoting its degradation, we sought to further elucidate the molecular mechanisms by which IRE1 is delivered into ER-phagy compartments. Lysosomal inhibitors such as CQ or bafilomycin A1 are commonly used to block ER-phagy; however, these inhibitors broadly suppress lysosomal function and cannot distinguish between different autophagy mechanisms. To overcome this limitation, we employed both genetic and pharmacological perturbations to dissect the specific autophagy pathway responsible for IRE1 clearance.

Micro-ER-phagy involves substantial membrane remodeling catalyzed by the ESCRT machinery (*32–34*). Therefore, to ask whether IRE1 clearance relies on micro-ER-phagy and, if so, to identify the ESCRT components participating in the process, we implemented a CRISPRi-based approach to systematically downregulate individual ESCRT genes. To this end, we designed a panel of guide RNAs targeting specific ESCRT components and, for comparison, included key regulators of macro-ER-phagy. To maximize the degree of IRE1 degradation, cells were subjected to prolonged (16 hours) ER stress for the analyses (Fig. S3C and S3D), reasoning that knockdown (KD) of genes required for IRE1 degradation under ER stress would yield detectably higher IRE1 levels at this time point. Indeed, CRISPRi-mediated KD of ESCRT components resulted in a marked increase in IRE1 levels after 16 hours of ER stress treatment (Fig. 4F). Flow cytometric analyses identified 21 out of 29 ESCRT components, the knock down of which significantly blocked IRE1 degradation under ER stress (16 components, p < 0.0001; 3 components, p < 0.01; 2 components, p < 0.05) (Fig. 4F), indicating that IRE1 degradation relies heavily on the ESCRT machinery.

Since there is an extensive functional redundancy among ESCRT components, we also expressed a dominant-negative VPS4A mutant (E228Q) to inhibit ESCRT-dependent microautophagy (*35*). VPS4 serves as a master regulator of the ESCRT pathway, and over-expression of the dominant-negative VPS4A mutant (E228Q) inhibits ESCRT-dependent processes (*35*). We observed that overexpression of VPS4A (E228Q) led to sustained IRE1 activity (as assessed both by XBP1s induction and IRE1 phosphorylation), while overexpression of its wild-type (WT) counterpart had a negligible effect (Fig. 4G, 4H and 4I). Furthermore, a CHX-chase assay revealed that VPS4A (E228Q) expression blocked IRE1 degradation under ER stress, whereas cells expressing VPS4A (WT) exhibited IRE1 degradation dynamics comparable to non-transfected controls (Fig. 5A). Together, these results demonstrate that ESCRT-dependent micro-ER-phagy orchestrates the ER stress-induced degradation of IRE1, thereby terminating its signaling activity.

**Figure 5.**
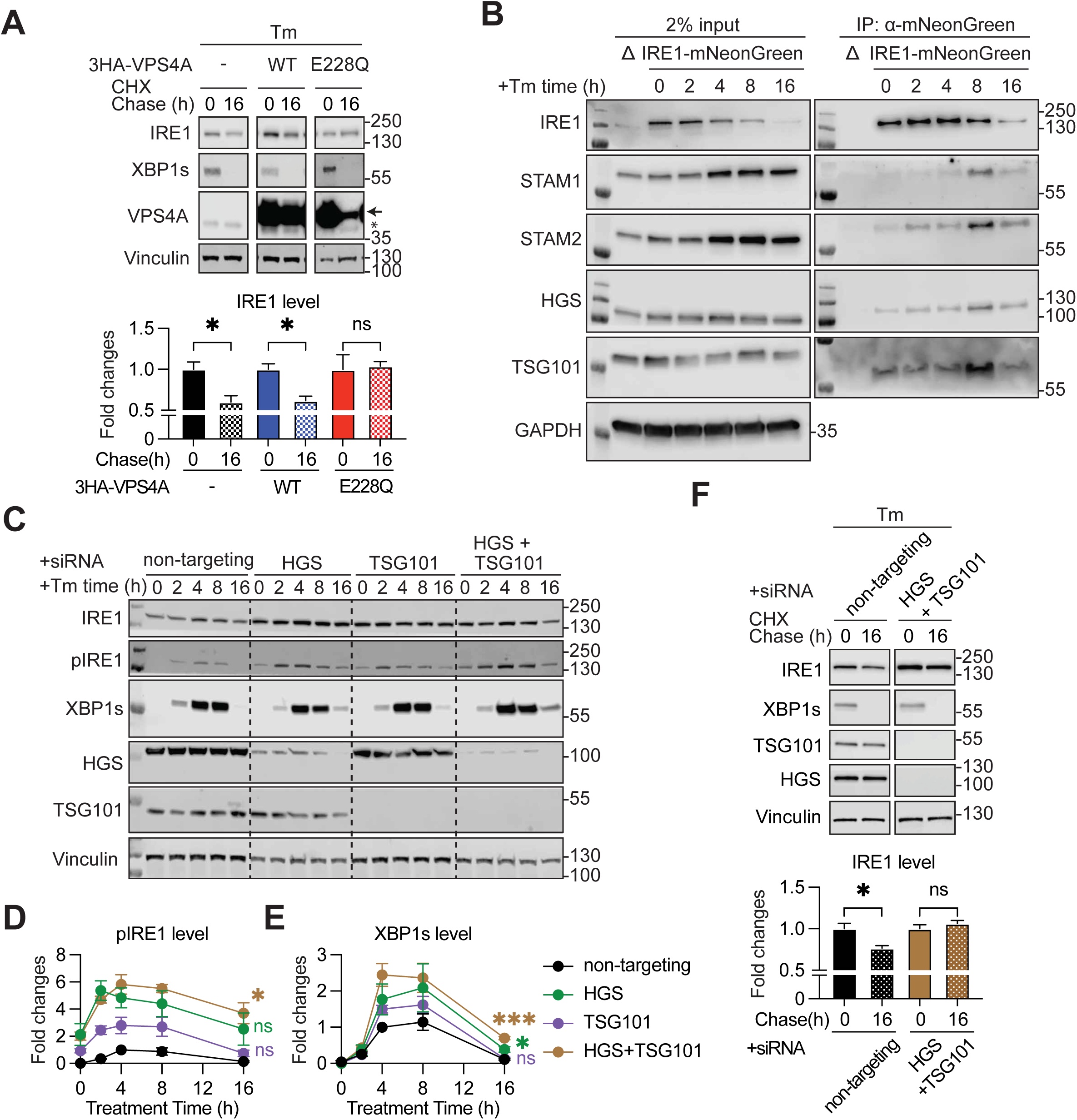
ESCRT-dependent micro-ER-phagy attenuates IRE1 activity and resolves its foci. (A) IRE1 degradation under ER stress through micro-ER-phagy. Top: CHX-chase assay tracking endogenous IRE1 protein levels at the 16 h time point in cells expressing VPS4A WT, the E228Q mutant, or the non-transfected control. Bottom: Quantification of IRE1 levels from the upper panel. (Error bars indicate SD from n=3 independent experiments) (ns: not significant; * p < 0.05). (B) ER stress enhances the interaction between IRE1 and ESCRT-0/TSG101. Cells exogenously expressing IRE1-mNeonGreen were treated with Tm for 0, 2, 4, 8, and 16 h. At each time point, cell lysates were subjected to immunoprecipitation (IP) using anti-mNeonGreen magnetic beads. The resulting IP fractions were analyzed by Western blotting with antibodies against HGS, STAM1, STAM2, and TSG101. Notably, these interactions were enhanced, peaking at the 8 h time point of ER stress. (C) Depletion of HGS and/or TSG101 prolongs IRE1 phosphorylation and XBP1s induction. Cells expressing endogenous IRE1 were treated with Tm for 0, 2, 4, 8, and 16 h. IRE1 activity attenuation was monitored via its phosphorylation status and XBP1s induction. To deplete ESCRT-0/TSG101, cells were transfected with siRNAs targeting HGS, TSG101, or both. Silencing HGS and/or TSG101 inhibited this timely IRE1 activity attenuation. (D) Quantification of IRE1 phosphorylation levels from (C). (Error bars indicate SD from n=3 independent experiments) (E) Quantification of XBP1s induction levels from (C). (Error bars indicate SD from n=3 independent experiments) (F) Knocking down TSG101 and HGS blocks ER stress-induced IRE1 degradation. Top: CHX-chase assay tracking IRE1 protein levels at the 16 h time point in cells transfected with siRNAs targeting HGS and TSG101 or the non-targeting control. Bottom: Quantification of IRE1 levels from the upper panel. (Error bars indicate SD from n=3 independent experiments) (ns: not significant; * p<0.05)

Conversely, we showed that IRE1 activity attenuation and foci resolution remained unaffected when we inhibited ER-to-Lysosome-Associated Degradation (ERLAD) and macro-ER-phagy using chemical inhibitors or genetic perturbation of the respective pathways (*18*, *36*, *37*). To this end, we first blocked LC3 lipidation with 3-methyladenine (3-MA) and wortmannin (*38*). Live-cell fluorescence imaging demonstrated that co-treatment with Tm and either 3-MA or wortmannin did not affect IRE1 foci formation dynamics or frequency (Fig. S9A). Similarly, IRE1 degradation, IRE1 phosphorylation levels, and IRE1 activity kinetics were unaffected in *ATG5* or *ATG7* KO cells (Fig. S9B and S9C). Moreover, deletion of *ATG5* or *ATG7* had no impact on IRE1 foci formation (Fig. S9D). We also confirmed these results with CRISPRi KD of key components in the macroautophagy and ERLAD genes, as well as macro-ER-phagy receptors (Fig. S10A).

Finally, we excluded the involvement of chaperone-mediated autophagy (CMA) (*39*). To this end, we examined IRE1 activity, as well as its foci formation and resolution in LAMP2A KO cells (Fig. S9E-H). None of these properties were affected by LAMP2A KO.

Together, these findings provide compelling functional evidence that IRE1 foci and activity are resolved exclusively through ESCRT-mediated micro-ER-phagy and delineate the specific ESCRT components involved in the pathway, while excluding macro-ER-phagy, ERLAD, and CMA as drivers of IRE1 foci and activity attenuation.

### Recruitment of IRE1 to ESCRT-0/TSG101 is required to terminate its activity

Because the ESCRT-0 complex and ESCRT-I subunit TSG101 serve as the primary initiators for cargo recognition in ESCRT-dependent processes (*34*, *40*), we first examined whether they interact with IRE1. To test this, we immunoprecipitated IRE1-mNeonGreen across a time course of ER stress and examined the potential interaction of IRE1 with ESCRT components (Fig. 5B). We found that ER stress enhanced the association of IRE1 with ESCRT-0 proteins (STAM, STAM2, and HGS), as well as with TSG101. Even as total IRE1 levels began to decline after 8 hours of ER stress, the immunoprecipitated fractions showed increased or sustained binding of these ESCRT components to IRE1-mNeonGreen (Fig. 5B).

To further investigate the functional significance of the interaction between IRE1 and ESCRT-0/TSG101, we employed siRNA-mediated KD of HGS and/or TSG101 (Fig. 5C). In cells depleted of either TSG101 or HGS, Tm treatment resulted in prolonged IRE1 phosphorylation and elevated XBP1s expression compared to control cells treated with non-targeting siRNA. Notably, simultaneous depletion of both TSG101 and HGS hypersensitized cells to ER stress, characterized by significantly more sustained IRE1 phosphorylation and higher XBP1s levels (Fig. 5D and 5E). These findings establish that TSG101 and HGS are essential for the timely attenuation of IRE1 activity. While IRE1 phosphorylation remained persistent in a hyperactive state in HGS/TSG101-depleted cells, XBP1s levels—though initially higher—eventually declined. This dissociation reflects the previously established proteasomal turnover of XBP1s (*13*, *14*), a process distinct from ESCRT-mediated regulation and therefore expected to be unaffected by HGS/TSG101 deficiency. Consistent with these results, CHX-chase assays revealed that simultaneous KD of both TSG101 and HGS blocked the lysosomal IRE1 degradation under ER stress (Fig. 5F).

Consistent with these results, cells reduced in HGS or TSG101 levels by CRISPRi displayed an increase in the number and persistence of IRE1 foci compared to negative controls, and the IRE1 foci remained stable and failed to attenuate at later time points (Fig. S10B). Conversely, knockdown of ATG5, ATG7, or macro-ER-phagy receptors had no effects on IRE1 foci formation and resolution, yielding dynamics comparable to those observed in control cells (Fig. S10C).

Collectively, these results demonstrate that disrupting the initial step of ESCRT-dependent micro-ER-phagy (including substrate recognition by ESCRT-0/TSG101) blocks the ER stress-induced IRE1 degradation, leading to sustained IRE1 activity and unresolvable IRE foci.

### ER stress-induced ubiquitylation of IRE1 mediates ESCRT-0 interaction to promote micro-ER-phagy

In our ESCRT panel CRISPRi screen, several of the top hit components—HGS, STAM, STAM2, VPS36, and TSG101—possess binding domains for ubiquitin chains, such as ubiquitin-interacting motifs (UIMs in HGS, STAM, and STAM2), a ubiquitin E2 variant (UEV in TSG101), motif and GRAM-like ubiquitin binding domain (GLUE domain in VPS36) (*40*). These structural features suggest that ubiquitin recognition directs ESCRT-mediated sorting of IRE1, mirroring the canonical capture of ubiquitinated transmembrane cargo into multivesicular bodies. Because ESCRT-0 and ESCRT-I function as the primary components for substrate recognition, we focused on investigating whether their physical interactions with IRE1 depend on ubiquitylation.

To test this notion, we employed tandem ubiquitin-binding entity 2 (TUBE2) immunoprecipitation to isolate all ubiquitylated proteins in cells (*41*), followed by immunoblotting for IRE1-mNeonGreen to demonstrate that ER stress promotes IRE1 ubiquitylation (Fig. 6A). We observed a time-dependent shift of IRE1-mNeonGreen toward higher molecular weight species at 4 and 8 hours post-treatment in the TUBE2-IP samples (Fig. 6A), while the overall ubiquitylation level in whole-cell lysates remained unchanged under ER stress. Notably, the timing of this ubiquitylation coincided with enhanced recruitment of ESCRT-0/TSG101 to IRE1 (Fig. 5B). Thus, ER stress promotes the ubiquitylation of IRE1.

**Figure 6.**
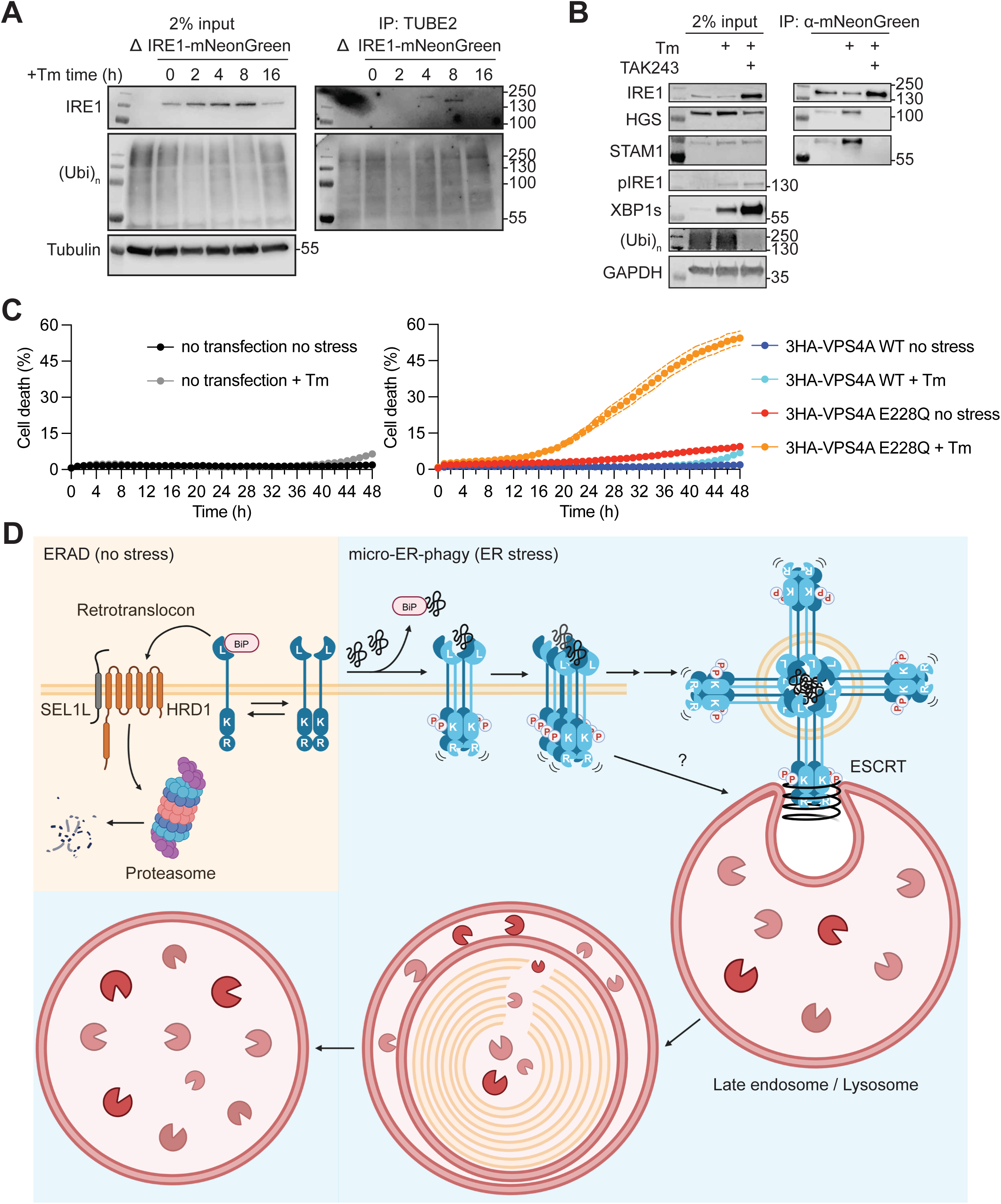
ER stress induces IRE1 ubiquitylation to facilitate its interaction with the ESCRT machinery. (A) ER stress induces IRE1 ubiquitylation. Cells exogenously expressing IRE1-mNeonGreen were treated with Tm for 0, 2, 4, 8, and 16 h. Cell lysates were subjected to IP using TUBE2 magnetic beads to capture ubiquitylated proteins. The resulting IP fractions were analyzed by Western blotting with antibodies against mNeonGreen. At 4 and 8 h of ER stress, higher-molecular-weight species corresponding to full-length IRE1-mNeonGreen were robustly detected, indicating its polyubiquitylation. By 16 h, these higher-molecular-weight bands vanished, marking the attenuation of IRE1 ubiquitylation. (B) The interaction between IRE1 and ESCRT-0 is mediated by ubiquitylation. Cells exogenously expressing IRE1-mNeonGreen were treated with Tm alone or in combination with the E1 ligase inhibitor TAK243 for 8 h, and compared with untreated cells as a control. Cell lysates were subjected to IP using anti-mNeonGreen magnetic beads. The resulting IP fractions were analyzed by Western blotting with antibodies against HGS and STAM1. While ER stress enhanced the IRE1 and ESCRT-0 interaction, pharmacological inhibition of ubiquitylation via TAK243 completely abolished this stress-induced association. (C) Micro-ER-phagy is essential to resolve ER stress-induced cell death. Cell death kinetics were monitored every hour for 48 h. To inhibit micro-ER-phagy, a dominant-negative VPS4A mutant (E228Q) was expressed, with WT VPS4A overexpression and non-transfected conditions serving as controls. Cells expressing WT VPS4A or those under non-transfected conditions showed minimal cell death even under persistent ER stress, suggesting that these cells possess the capacity to resolve ER stress. While expression of the VPS4A (E228Q) mutant alone had negligible impact on cell survival, it robustly sensitized cells to ER stress-induced cell death, underscoring the physiological importance of micro-ER-phagy in maintaining cell viability during UPR resolution. (Error bars indicate SEM from n=4 independent experiments) (D) Working model: Under basal conditions, monomeric IRE1 serves as an ERAD substrate undergoing steady-state proteasomal degradation. Upon ER stress, the degradation of IRE1 is rerouted to a lysosomal pathway. Unfolded proteins trigger higher-order oligomerization of IRE1, driving the formation of narrow ER membrane tubules. This spatial organization likely provides high-avidity/multivalent interaction sites for ESCRT-dependent micro-ER-phagy, targeting the assembled foci to late endosomes/lysosomes for clearance.

We next asked whether IRE1 ubiquitylation is required for its interaction with the ESCRT machinery. To this end, we treated cells with Tm to induce ER stress for 8 hours (Fig. 6B), and immunoprecipitated IRE1-mNeonGreen to examine its interaction with ESCRT-0. As expected, ER stress enhanced IRE1 and ESCRT-0 interaction (Fig. 6B). By contrast, when we co-treated cells with Tm and TAK243, an E1 ubiquitin-activating enzyme inhibitor (*42*), for 8 hours, the interaction between IRE1 and ESCRT-0 was abolished. These findings indicate that the interaction between IRE1 and ESCRT machinery is ubiquitylation dependent (Fig. 6B).

To assess the functional consequences of ESCRT recognition of ubiquitylated IRE1, we blocked ubiquitylation by co-treatment with both Tm and TAK243 and fixed cells after 8 hours post-treatment for immunofluorescence analysis (Fig. S11A, S11B). blocking ubiquitylation prevented ER stress-induced IRE1 foci from colocalizing with lysosomes (Fig. S11A, S11B). By contrast, 8 hours of Tm treatment alone induced IRE1 foci that significantly colocalized with lysosomes (Fig. 1G and 1J; p ≤ 0.001). Disruption of the ubiquitylation also inhibited ER stress-induced lysosomal degradation of IRE1 (Fig. S11C, S11D). As expected, IRE1 levels remained unchanged when cells were co-treated with Tm and TAK243 in the CHX-chase assays (Fig. S11E, S11F). Surprisingly, XBP1s degradation persisted and remained sensitive to MG132, indicating it continued to undergo proteasomal degradation. Unexpectedly, because canonical proteasome dependent protein degradation (including that described for XBP1s) relies on ubiquitylation, that is blocked by TAK243 (*13*). This result suggests that XBP1s degradation can bypass the ubiquitylation step for proteasomal targeting.

Consequently, inhibition of ubiquitylation with TAK243 rendered IRE1 constitutively active, resulting in sustained IRE1 phosphorylation and prolonged XBP1s induction under ER stress treatment, whereas Tm treatment alone induced the typical attenuation pattern for both IRE1 phosphorylation and XBP1s induction (Fig. S11E, S11F).

These findings indicate that inhibition of IRE1 ubiquitylation by TAK243 and suppression of lysosomal function by CQ yield comparable outcomes—impaired degradation and prolonged IRE1 signaling during ER stress. Together, the data point to a stepwise process in which ER stress triggers the ubiquitylation of IRE1, which in turn facilitates its recognition by the ESCRT machinery and subsequent delivery to lysosomes via micro-ER-phagy.

### Micro-ER-phagy is physiologically required to resolve ER stress and prevent cell death

Finally, to examine the physiological importance of micro-ER-phagy in resolving ER stress and maintaining cellular homeostasis, we evaluated cells expressing endogenously tagged IRE1-Halo under ER stress upon impairing micro-ER-phagy. In the absence of stress, cells expressing VPS4A (WT) showed low basal cell death rates comparable to non-transfected controls (Fig. 6C). Upon exposure to ER stress, both control populations, cells expressing VPS4A (WT) and non-transfected cells, maintained high survival rates, indicating that cells effectively resolved ER stress (Fig. 6C). By contrast, inhibition of ESCRT-dependent micro-ER-phagy by expressing the dominant-negative VPS4A (E228Q) mutant under ER stress conditions led to a dramatic increase in cell death (Fig. 6C). These findings demonstrate that micro-ER-phagy is a critical survival mechanism required to resolve ER stress and prevent cytotoxicity.

## Discussion

### Micro-ER-phagy terminates the activation of the ER stress sensor IRE1 upon persistent ER stress

The cell’s fate is intimately determined by ER quality control, which makes life-death decisions. Multiple mechanisms converge on maintaining ER homeostasis by balancing the ER’s protein folding load with the capacity of the chaperone machinery, achieved by controlling mRNA abundance and translation initiation rates. In addition, ER quality control exploits protein degradation to remove unfolded, misfolded, improperly assembled, and aggregated proteins by ERAD or ER-phagy. Historically, these degradation pathways were viewed as distinct axes from the UPR (*36*). ER-phagy has not been mechanistically or physically connected to the regulation of UPR pathways. In this work, we demonstrate that the UPR and ER-phagy are intimately intertwined. While it is well-established how ERAD targets IRE1 for degradation under basal conditions to restrain its signaling (*12*), the fundamental mechanisms governing how cells switch off active IRE1 during persistent stress have remained a major missing link in the field. In this work, we bridge this knowledge gap by demonstrating that cells resolve persistent UPR signaling by co-opting selective autophagy (ER-phagy). Upon induction of ER stress and IRE1 oligomerization, IRE1 switches its turnover pathway from the ubiquitin-proteasome system to selective degradation via ER-phagy. We dub this pathway ITEP (for IRE1-<u>T</u>argeted <u>E</u>R-<u>P</u>hagy). By executing this transition, ITEP provides the cell with an ultimate “off-switch” for the IRE1-branch of the UPR, ensuring signaling termination that is essential for cell survival under sustained ER stress.

### IRE1 high-order oligomers serve as the handle for micro-ER-phagy recognition

The *in situ* structure of IRE1 ER-lumenal filaments provides striking mechanistic insights into how IRE1’s cytosolic kinase and RNase domains may assemble into enzymatically active units. Each strand of the double-helical filament accommodates four IRE1 dimers per turn, thus corresponding to a 90 degrees azimuthal rotation per dimer along the helical path. The central C2 symmetry axis between the two-start strands aligns dimers from two opposing strands along the helical axis. In this geometry, the inter-strand distance separating aligned dimers from opposing strands is 8.1 nm, which is smaller than that of two adjacent dimers on the same strand (9.60 nm) (Fig. S12A), suggesting that the cytosolic domains assemble into inter-strand tetramers, allowing their activation. In this view, two back-to-back kinase/RNase modules, each from a different helical strand, are juxtaposed to associate front-to-front, as is required for *trans*-autophosphorylation and RNase activation (Fig. S12B). The proposed inter-strand connectivity repeated around IRE1-containing ER membrane tubes could explain the invariant 2.1 nm inter-strand gap observed in our cryo-ET reconstructions without the need to postulate the existence of ER-lumenal interstrand connections (Fig. S12B).

While the precise binding site of unfolded protein ligands on the IRE1 lumenal domain remains unknown, a potential binding groove and perhaps adjacent surface regions have been suggested to contribute to direct unfolded protein recognition (*4*, *29*). In our structural model, the inward-facing orientation of the putative peptide-binding grooves of the IRE1 lumenal domain filaments imply that only a discrete number of unfolded proteins can be trapped inside the nanoscale cavity within the center of the oligomeric tube inside the ER lumen. Because these misfolded substrates cannot readily diffuse away and access by chaperone-mediated disassembly machinery is sterically restricted within narrow ER membrane tubes, the oligomer is locked into a persistently active state. ER-phagy therefore emerges as an ideal molecular solution to mechanism for IRE1 termination IRE1 signaling.

Mechanistically, the oligomerized macroscopic nature of IRE1 foci may provide a powerful platform of multivalency by clustering ubiquitin-recognition sites in a spatially confined arrangement, creating a high-avidity substrate for ESCRT-0/I recognition. Furthermore, the high degree of membrane curvature energetically primes these tubules for scission, which would lower the energy barrier for the ESCRT machinery to pinch and extract the IRE1 clusters subdomains into the late-endosome/lysosome. Such multivalent recruitment would help render the transition from the ER to the late-endosome/lysosome energetically favorable. Indeed, recent studies have shown that *XBP1* mRNAs are not recruited into IRE1 foci, suggesting that these assemblies serve functions beyond *XBP1* mRNA splicing (*43*). Interestingly, whereas constitutive activation of IRE1 (I642G) with 1NM-PP1—which preserves IRE1 as diffuse, small oligomers without forming foci (*9*)—promotes cell survival (*6*), blocking ITEP causes higher-order oligomeric IRE1 foci to accumulate and exacerbates ER stress-induced cell death. Together, these observations raise the intriguing possibility of a functional dichotomy within the active IRE1 pool, wherein diffuse small oligomers primarily support adaptive survival signaling, while persistent higher-order oligomeric foci shift cellular outcomes toward cell death. Since we observe massive amounts of membranes in the whorls sequestered in the IRE1-positive late-endosomal/lysosomal compartments, it is attractive to speculate that this mechanism is processive and engulfs adjacent ER membranes and lumenal contents, including locally sequestered unfolded proteins destined for degradation. Beyond proteotoxic stress, lipid stress also activates IRE1 and induces high-order oligomer IRE1 foci (*44*), suggesting that ESCRT-mediated clearance may represent a conserved mechanism maintaining lipid and protein homeostasis.

### IRE1 is a unique ER-phagy receptor containing a lumenal domain that senses unfolded proteins and directs the degradation of ER unfolded proteins

Beyond terminating IRE1 signaling, ITEP serves as a master reset button for the organelle. During the UPR, the ER undergoes massive expansion to accommodate the unfolded protein load. Our data suggest that by selectively removing IRE1 during ER stress, ITEP concurrently delivers excess ER membrane to the endosome/lysosome to counterbalance this expansion (*17*). These results define IRE1 as a unique lumenal-sensing micro-ER-phagy receptor. Unlike other known ER-phagy receptors, which rely on ER chaperones to sense unfolded proteins in the ER lumen (*18*, *45*, *46*), IRE1 itself is capable of directly coupling the internal protein folding state to the catabolism of the organelle.

Studies on rhodopsin demonstrated that IRE1 activation shifts the degradation route of unfolded protein substrates from proteasomal to lysosomal pathways (*47*). Our findings provide a mechanistic framework for these observations, suggesting that IRE1 may be the recognition handle that directs unfolded substrates sequestered in IRE1 foci-adjacent ER regions to endosomes/lysosomes for degradation.

### Therapeutic implications of targeting the ITEP off-switch

Our identification of ITEP as the long-missing off-switch for IRE1 provides a novel therapeutic framework. The failure to attenuate IRE1 signaling is increasingly recognized as a driver of human disease, including neurodegeneration, autoimmune diseases, metabolic disorders, and cancers (*1*). Persistent IRE1/XBP1 activation fuels chronic inflammatory responses in autoimmune diseases (*48–50*), while impaired resolution of IRE1 triggers sustained RIDD and cell death in neurodegenerative disorders (*9*, *51*). Furthermore, many cancer cells exploit unattenuated IRE1 activity to adapt to proteotoxic stress and promote survival (*52–54*). By uncovering how ITEP resets IRE1 signaling, our work reveals promising therapeutic avenues to target aberrantly sustained UPR activity across these pathological contexts. Modulating ITEP or the oligomer equilibrium—either by enhancing micro-ER-phagy to clear persistent foci and resolve chronic stress, or by inhibiting ITEP to disrupt adaptive ER diffuse small-oligomer signaling and sensitize resistant tumors—offers a versatile strategy to restore proteostasis or selectively eliminate diseased cells.

## Acknowledgments

We thank all the members of the Costa-Mattioli, Frost, and Walter labs for insightful discussions. We thank Joseph O’Connell for the laboratory support at UCSF; Meridee Mannino, Hongyi Zhou, Nathaniel Talledge, Po-Lin So, and Loan Doan for the laboratory support at Altos Labs and Buck Research Institute. We thank David Bulkley, Garrett Greenan, and Glenn Gilbert for EM facility management.

## Authors Contributions

T.-W.L., A.F., and P.W. conceived the project and supervised the research. T.-W.L. designed the experiments with input from P.W. and A.F.. T.-W.L., J.W., and T.G.L. conducted cryo-EM experiments. N.T. fabricated and provided micropatterned EM grids. T.-W.L., N.S., and C.M.N. performed live-cell imaging, and M.B. carried out live-cell imaging analysis. T.-W.L., R.M., A.S., and Y.L. contributed to biochemistry and cell biology experiments. M.C.-M. and R.M.S. provided critical insights and suggestions. T.-W.L., A.F., and P.W. analyzed and interpreted the overall data and wrote the original manuscript draft. All authors discussed the results and contributed to the review and editing of the final manuscript.

---

**Figure S1.**
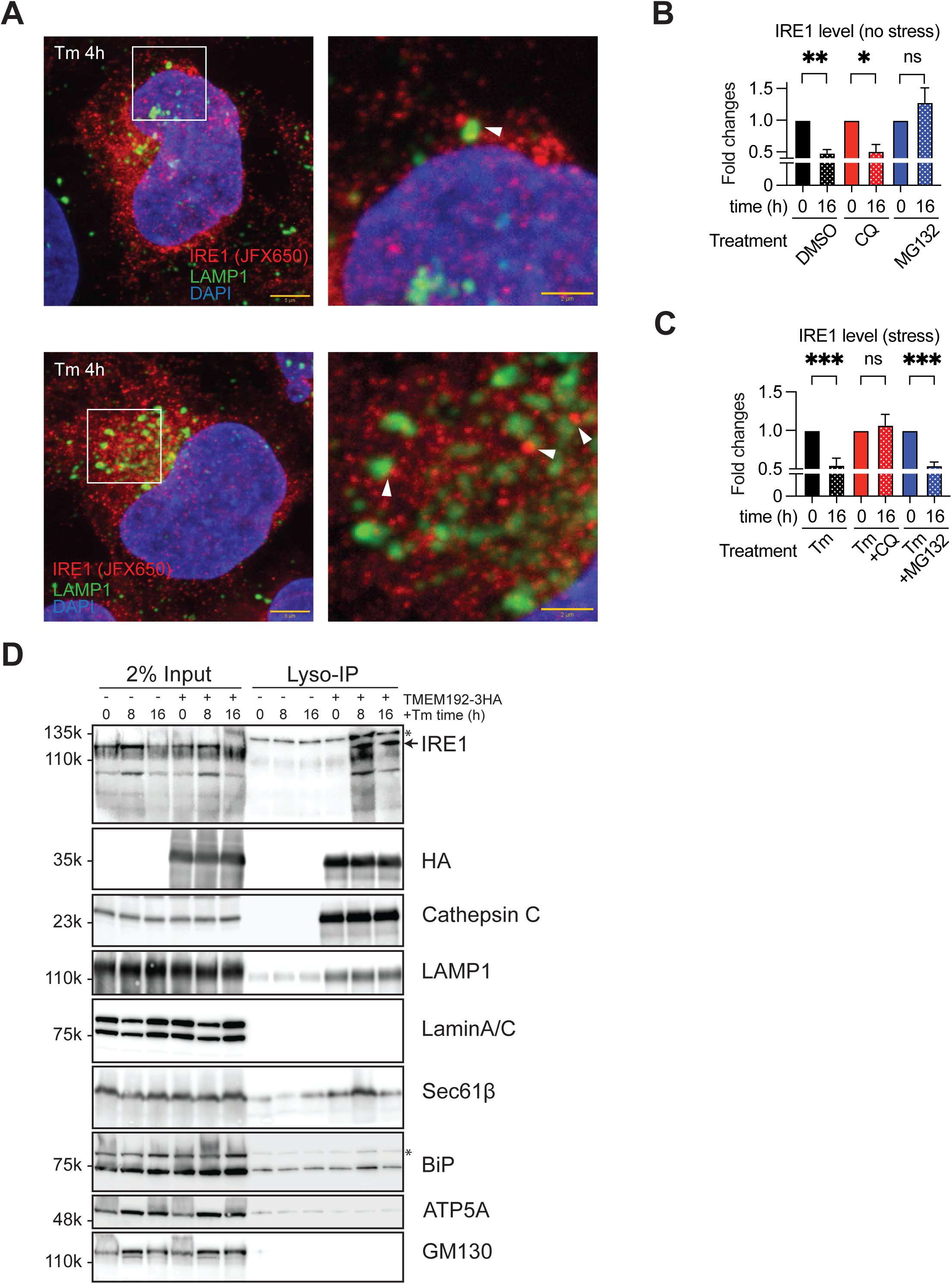
(A) Immunofluorescence images showing cells with endogenous IRE1-HaloTag labeled with JFX650 dye prior to fixation. Following 4 hours of Tm treatment, stress-induced IRE1 clusters into prominent foci that localize in close proximity to LAMP1-positive lysosomes. Scale bars: 2 μm. (B) Quantification and comparison of the IRE1 level at 0 and 16 h of ER stress from Fig. 1D (Error bars indicate SD from n=4 independent experiments) (ns: not significant; * p<0.05) (C) Quantification and comparison of the IRE1 level at 0 and 16 h of ER stress from Fig. 1E (Error bars indicate SD from n=4 independent experiments) (ns: not significant; * p<0.05) (D) Immunoblot analysis of the whole set of organelle markers from Fig. 1L. The enrichment and integrity of the lysosomal compartment were confirmed by the robust presence of LAMP1 (lysosomal membrane marker) and Cathepsin C (lysosomal lumen marker) in the Lyso-IP fractions. Conversely, the exclusion of GM130 (Golgi apparatus), ATP5A (mitochondria), and Lamin A/C (nucleus) demonstrates the structural purity of the isolated lysosomes and the absence of cytosolic organelle contamination. Although a minor background signal for the ER chaperone BiP (ER lumen marker) was observed under basal non-stressed conditions due to residual non-specific binding, the crucial enrichment of Sec61β (ER membrane marker) within the Lyso-IP fractions under ER stress underscores the targeted trafficking of ER components into the lysosomal lumen.

**Figure S2.**
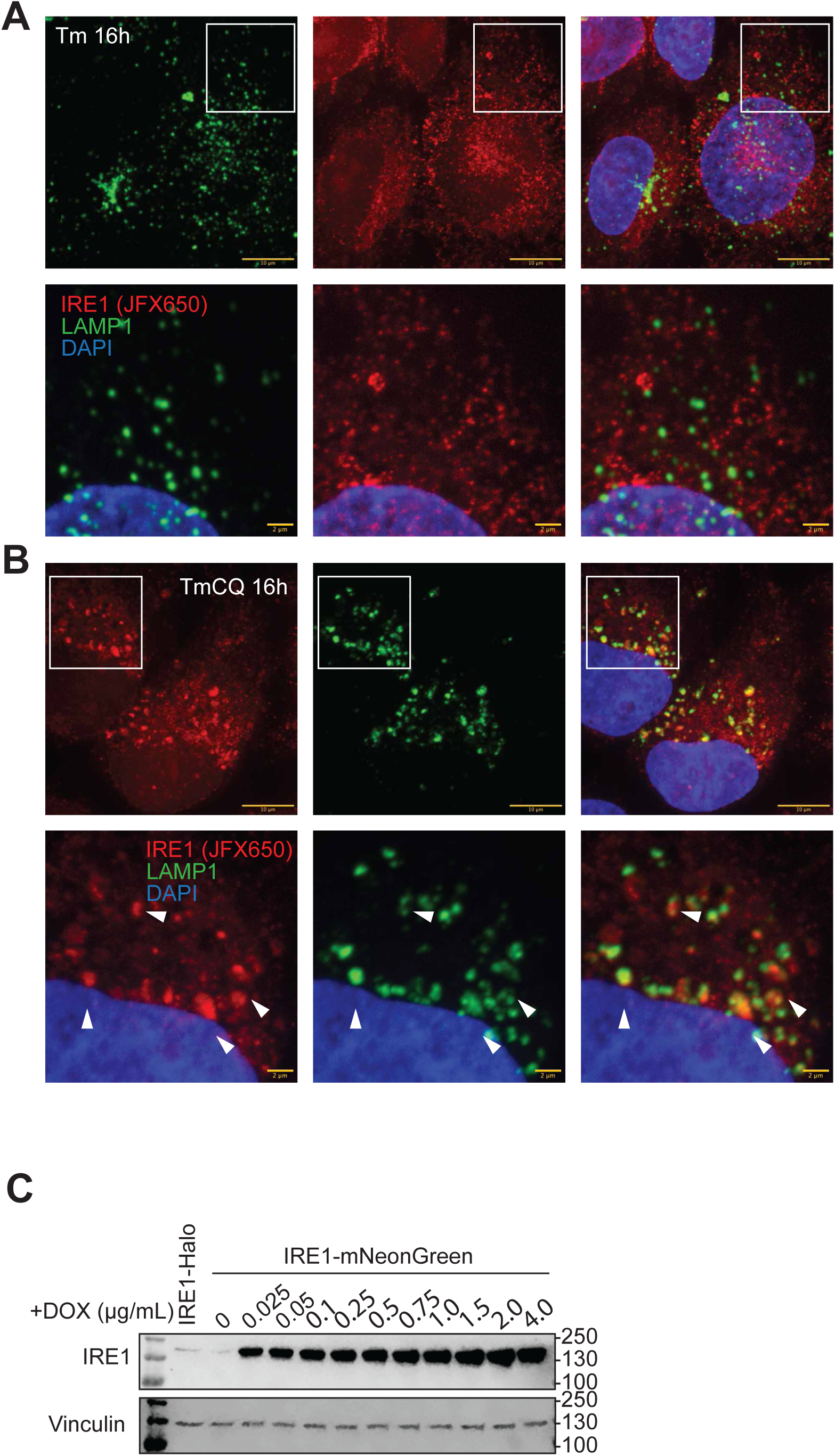
(A) Recovery and resolution of ER stress-induced IRE1 foci after 16 hours of Tm treatment. Immunofluorescence visualization of endogenous IRE1-HaloTag sequentially labeled with JFX650 before and after 16 hours of Tm treatment. IRE1 forms a similar pattern as its basal non-stressed state. The dissolution of foci and their disappearance from LAMP1-positive lysosomes highlight the functional completion of the lysosomal degradation, indicating the attenuation of ER stress. Scale bars: 2 μm. (B) Retention of encapsulated IRE1 foci inside lysosomes after 16 h of Tm and CQ co-treatment. Immunofluorescence visualization of endogenous IRE1-HaloTag sequentially labeled with JFX650 before and after 16 hours of Tm and CQ co-treatment. Despite the extended 16 h window, IRE1 clusters do not undergo degradation but remain as distinct foci encapsulated within LAMP1-positive lysosomes, validating that CQ blocks the terminal clearance of internalized IRE1. (C) Comparison of expression levels between endogenously HaloTagged IRE1 and DOX-inducible IRE1-mNeonGreen. After normalization to vinculin as a loading control, IRE1-mNeonGreen expression (induced with 0.5 μg/ml DOX) is ∼16.5-fold higher than endogenous IRE1-Halo levels.

**Figure S3.**
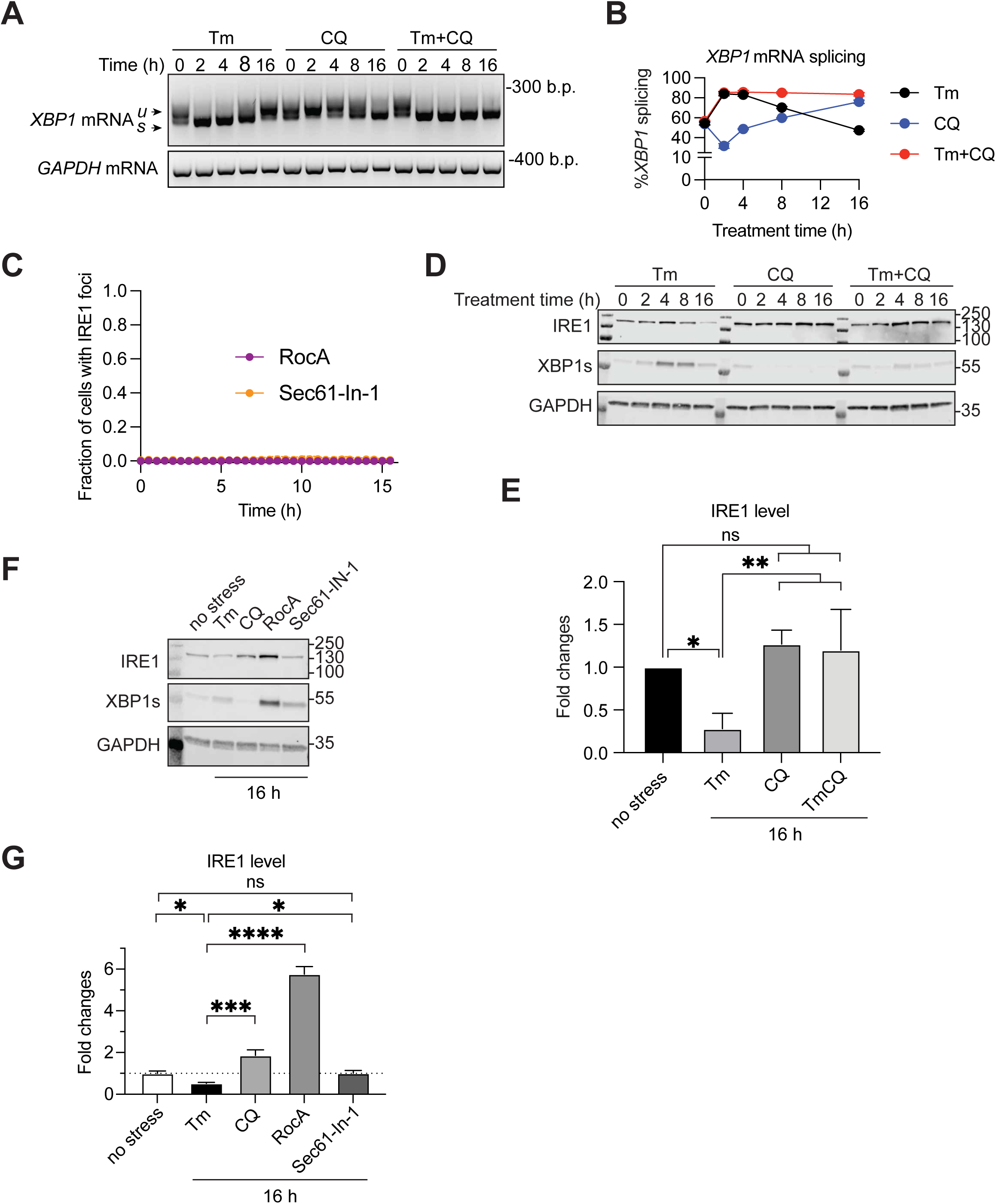
(A) Time-course monitoring of *XBP1* mRNA splicing in DOX-inducible IRE1-mNeonGreen cells. Cells were treated with Tm, CQ, or a combination of both (Tm+CQ) for 0, 2, 4, 8, and 16 h. IRE1 activity was evaluated by measuring spliced (s) and unspliced (u) *XBP1* mRNA transcripts via reverse transcriptase PCR. (B) Quantification of *XBP1* mRNA splicing from (A). (Error bars indicate SD from n=3 independent experiments) (ns: not significant; **** p<0.0001; *** p<0.001; ** p<0.01; * p<0.05). (C) Live-cell imaging analysis of IRE1-mNeonGreen foci formation upon RocA or Sec61-In-1 treatment. Neither RocA nor Sec61-In-1 induces IRE1 foci formation. (Error bars indicate SD from n=3 independent experiments.) (D) Time-course monitoring of IRE1 level and XBP1s induction in cells exogenously expressing IRE1-mNeonGreen. Cells were treated with Tm, CQ, or a combination of both (Tm+CQ) for 0, 2, 4, 8, and 16 h. (Error bars indicate SD from n=3 independent experiments) (E) Quantification of IRE1 levels after 16 h of treatment from (D). IRE1 levels were normalized to the untreated control (0 h). (Error bars indicate SD from n=3 independent experiments) (ns: not significant; ** p<0.01; * p<0.05). (F) Comparison of IRE1 levels in cells exogenously expressing IRE1-mNeonGreen under distinct modes of IRE1 activation. Cells were treated for 16 h with Tm to induce unfolded protein accumulation (accompanied by IRE1 foci formation), or with CQ, RocA, or Sec61-In-1 to trigger TRES (without IRE1 foci formation). (G) Quantification of IRE1 levels from (F). (Error bars indicate SD from n=3 independent experiments) (ns: not significant; **** p<0.0001; *** p<0.001; ** p<0.01; * p<0.05).

**Figure S4.**
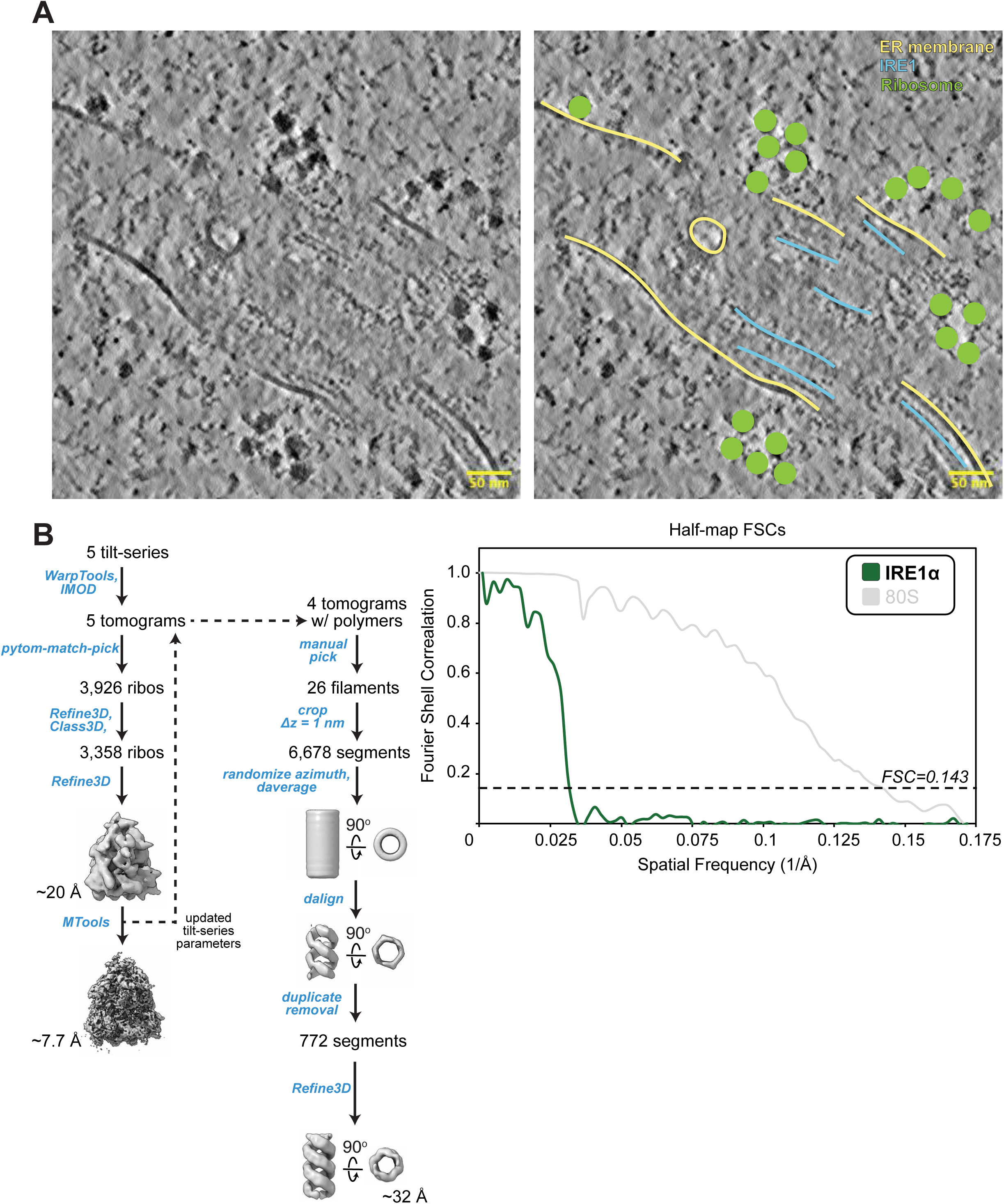
(A) Tomographic slices of the IRE1 focus reveal that the IRE1 tubular membrane is continuous with ribosome-bound ER membranes. Ribosome: green circles; IRE1 filament: blue lines; ER membrane: yellow lines. Scale bars: 50 nm. (B) Subtomogram averaging process of *in situ* IRE1-mNeonGreen filaments.

**Figure S5.**
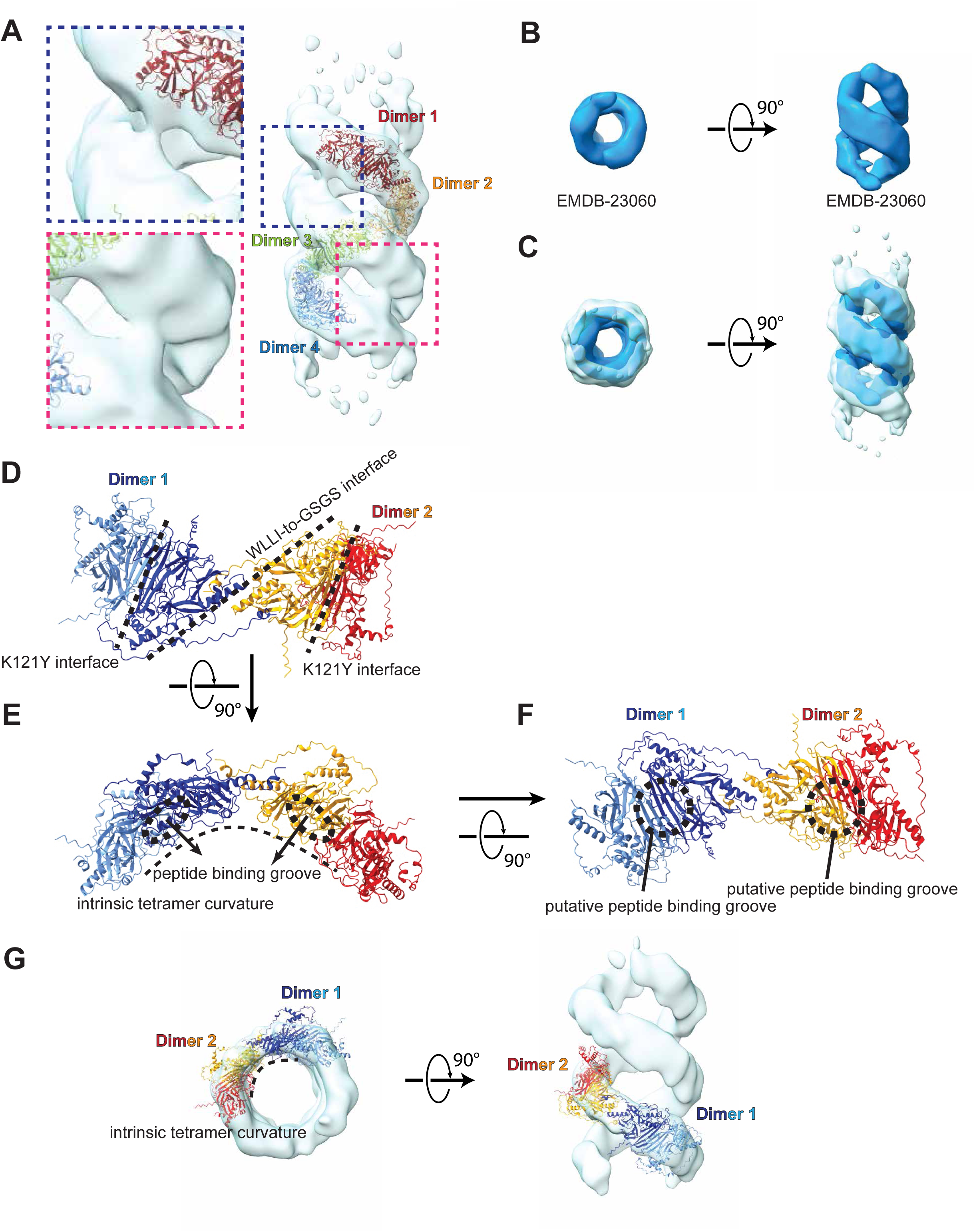
(A) Density from the two intertwined strands are connected at low contour density thresholds. (B) Sub-tomogram average of IRE1 helix (EMDB-23060) within membrane tubes upon 2 h of Tm treatment (*28*). (C) 3D overlay of two independent sub-tomogram average maps capturing the membrane-enclosed IRE1 helix at early ER stress (2 h Tm, blue) versus later ER stress with lysosomal retention (8 h Tm+CQ, light blue). The spatial overlay exhibits structural conservation between both conditions. Their overall morphology, cross-sectional width, axial helical pitch, and helix diameter are structurally similar. (D) AlphaFold3 prediction of 2 IRE1 lumenal domain dimers. The structural model showcases higher-order assembly mediated by two experimentally validated interfaces: the K121Y dimerization interface and the 359WLLI362-to-GSGS oligomerization interface. (E) An orthogonal 90-degree rotation from (D). The structural model reveals an intrinsic curvature within the 2 lumenal domain dimers. Their putative peptide-binding grooves are positioned facing toward the concave inside, mapping the spatial coordinates of potential unfolded protein clients interactions. (F) Another 90-degree rotation from (E). Their putative peptide-binding grooves are positioned facing toward the concave inside. (G) Fitting of 2 IRE1 lumenal domain dimers into the sub-tomogram average maps from Fig. 3F and 3G. The intrinsic curvature of the dimeric assemblies closely matches the helical curvature obtained from the sub-tomogram average, providing high confidence for the model fitting into the native electron density. (The cross-correlation between the Alphafold3 model and the density map was 0.8095. See Methods)

**Figure S6.**
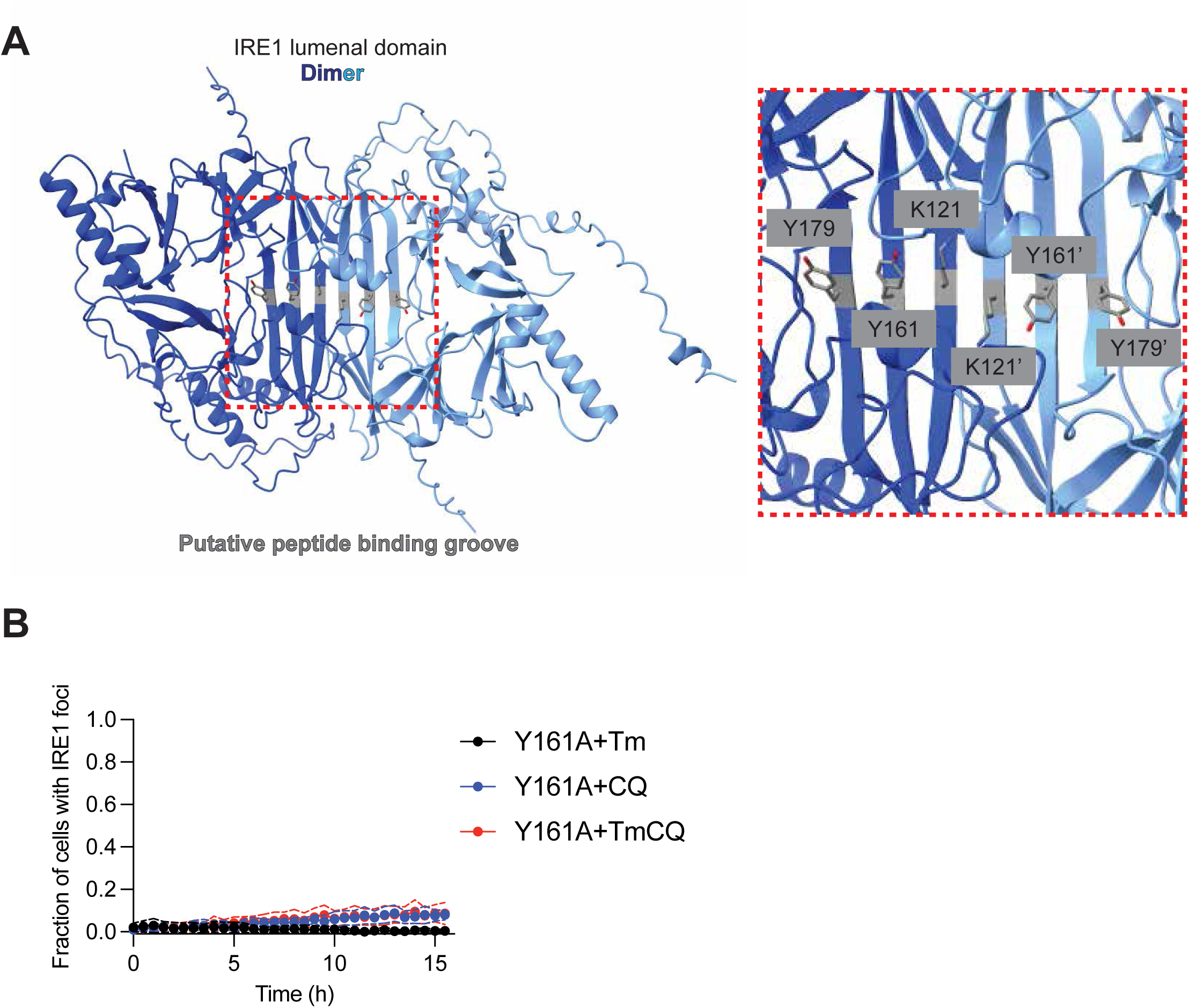
(A) Structural view of the putative peptide-binding groove in the IRE1 lumenal domain, highlighting key constituent amino acid residues (shown in gray, including Y161). (B) Dynamics of IRE1 foci formation in IRE1 (Y161A) cells treated with Tm, CQ, or both. IRE1 (Y161A) failed to form foci under Tm or CQ treatment alone, or upon co-treatment with Tm and CQ.

**Figure S7.**
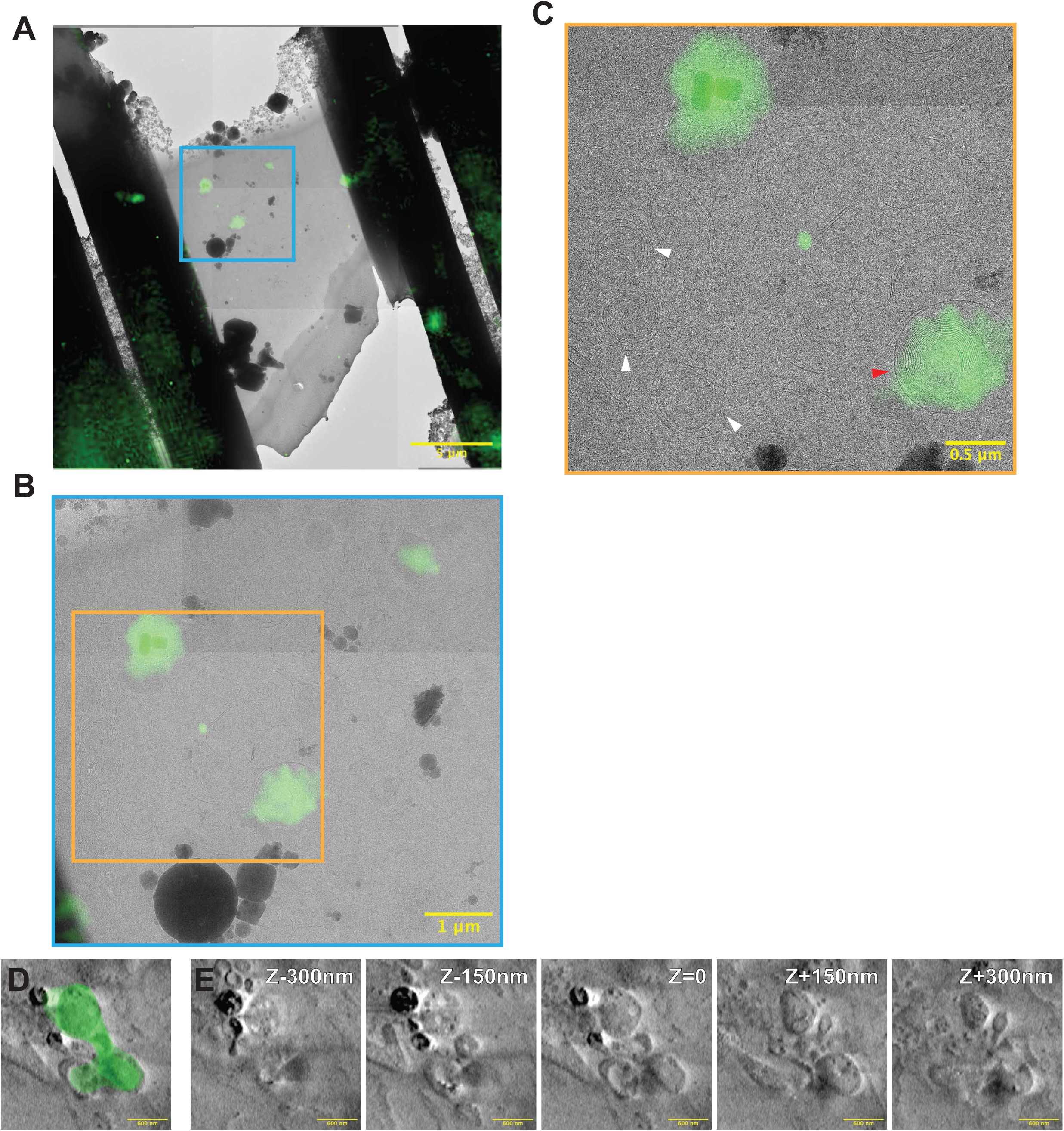
(A) Cryo-CLEM visualization of IRE1-mNeonGreen foci under prolonged ER stress. Correlative light and electron microscopy (CLEM) of cells expressing IRE1-mNeonGreen upon 8 hours of Tm-induced ER stress. The low-magnification cryo-TEM image was overlayed and correlated with the cryo-fluorescence image of IRE1-mNeonGreen foci to guide target localization. Scale bars: 5 μm. (B) High-magnification cryo-CLEM view of the IRE1 focus from the light blue square in (A). Scale bars: 1 μm. (C) High-magnification cryo-CLEM of the IRE1 focus shown from the orange square in (B). Micrographs resolve two populations of single-membrane compartment whorls inside the focus. Their morphology is nearly identical, with the sole distinction being that one population contains strong IRE1-mNeonGreen signals (highlighted with red arrow, detailed in Fig. 4D), whereas the other population (highlighted with white arrows) displays no fluorescence. Scale bars: 0.5 μm. (D) High-magnification view of correlated SEM and fluorescence images from Fig. 4A upon 8 h of Tm treatment. The zoom-in panel illustrates an IRE1 focus that co-localizes with the CD63-RFP marker. Scale bars: 600 nm. (E) Sequential 3D SEM slices from (D). Serial sections of the IRE1 focus reveal its detailed underlying late-endosome/lysosome membrane ultrastructure. Scale bars: 600 nm.

**Figure S8.**
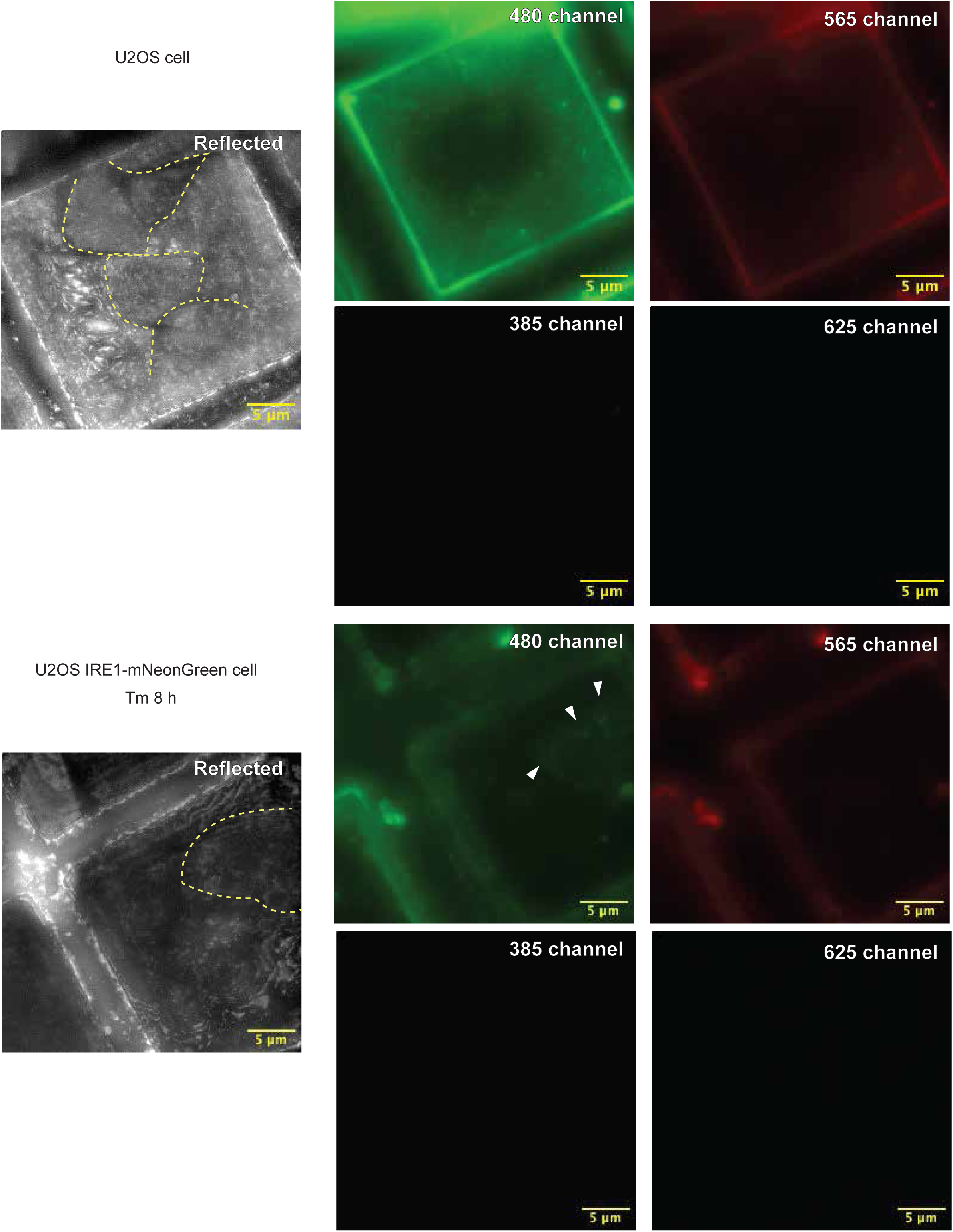
U2OS cells lacking IRE1-mNeonGreen expression (top) exhibit no detectable green fluorescence, whereas cells expressing IRE1-mNeonGreen (bottom) display distinct foci after 8 h of ER stress exclusively in the 488-nm channel. These controls confirm that the IRE1 foci observed under cryogenic conditions represent specific IRE1-mNeonGreen signals rather than cellular autofluorescence artifacts. Yellow dashed lines: cell boundary. White arrows: IRE1-mNeonGreen foci. Scale bars: 5 μm.

**Figure S9.**
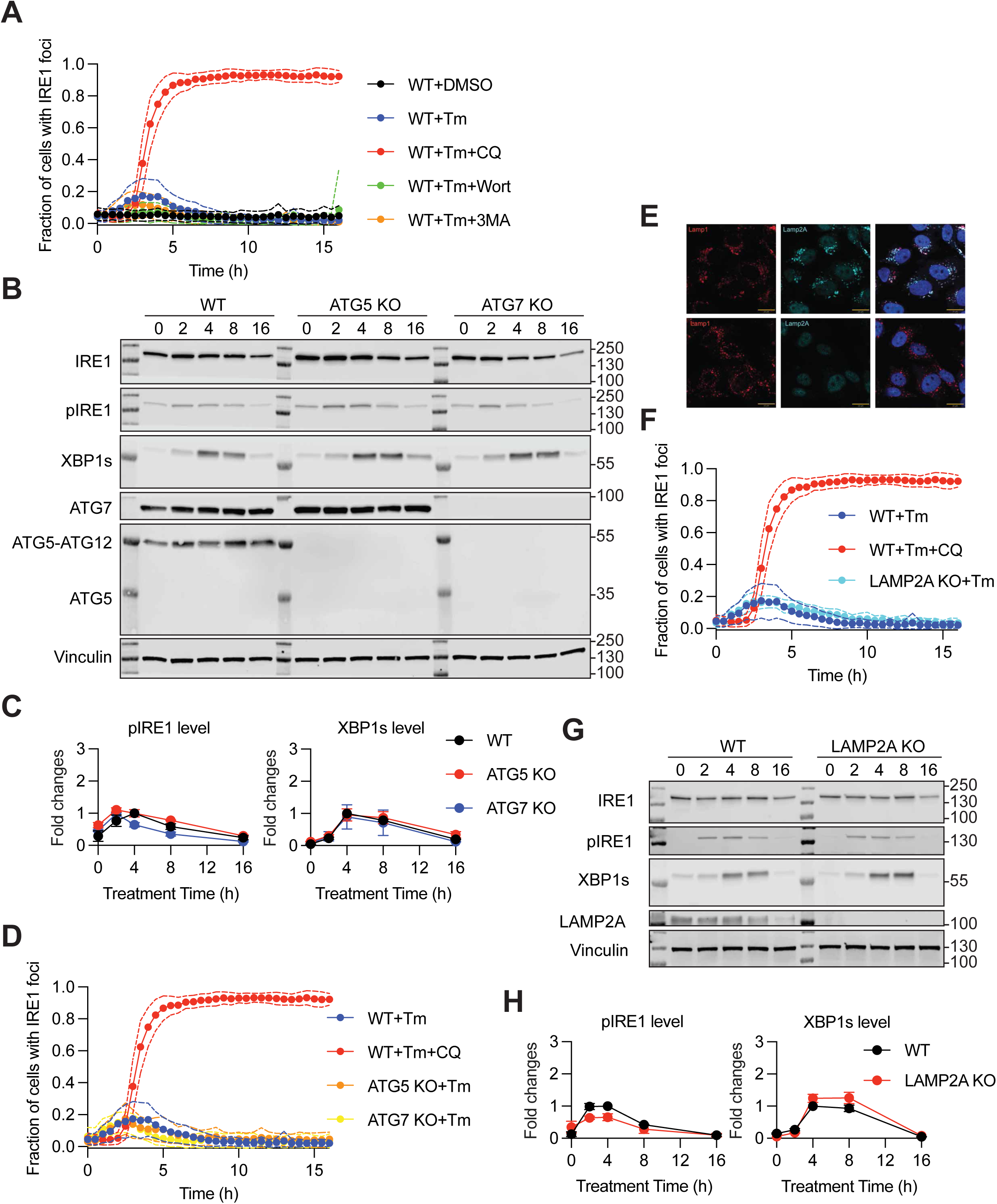
(A) Macroautophagy inhibitors do not alter IRE1 foci dynamics. Dynamics of IRE1 foci formation in WT cells treated with the macroautophagy inhibitors Wortmannin (Wort) or 3-Methyladenine (3-MA). Under Tm treatment, neither Wortmannin nor 3-MA altered IRE1 foci formation or inhibited its resolution, suggesting that classical macroautophagy is not the primary pathway responsible for resolving IRE1 foci. (B) Biochemical evaluation of IRE1 activity in WT, ATG5 KO, and ATG7 KO cells. Cells exogenously expressing IRE1-mNeonGreen were treated with Tm for 0, 2, 4, 8, and 16 h. IRE1 activity in WT and macroautophagy-null lines (ATG5 or ATG7 knockout) was evaluated by monitoring IRE1 phosphorylation and XBP1s induction over time. (C) Quantification of IRE1 phosphorylation levels and XBP1 induction from (B). WT, ATG5 KO, and ATG7 KO cells showed similar kinetics of IRE1 phosphorylation and XBP1s induction, further confirming that IRE1 activity attenuation occurs independently of macroautophagy. (D) Dynamics of IRE1 foci formation in WT, ATG5 KO, and ATG7 KO cells. Under Tm treatment, WT, ATG5 KO, and ATG7 KO cells exhibit comparable IRE1-mNeonGreen foci formation dynamics and propensity, suggesting that IRE1 foci resolution does not occur through macroautophagy. (Error bars indicate SD from n=3 independent experiments.) (E) Validation of chaperone-mediated autophagy (CMA)-null cells via LAMP2A knockout (KO). Immunofluorescence images of Cells exogenously expressing IRE1-mNeonGreen WT and LAMP2A KO U2OS cells. In WT cells, LAMP2A staining revealed characteristic lysosomal puncta, whereas this staining was reduced to background levels in LAMP2A KO cells. Scale bars: 20 μm. (F) Dynamics of IRE1 foci formation in WT and LAMP2A KO cells. Under Tm treatment, both WT and LAMP2A KO cells exhibit comparable IRE1-mNeonGreen foci formation dynamics and propensity, peaking at ∼3.5 h (∼20% of cells) and resolving over time to return to baseline by 16 h. These data suggest that IRE1 foci resolution does not occur through CMA. (Error bars indicate SD from n=3 independent experiments.) (G) Biochemical evaluation of IRE1 activity in WT and LAMP2A KO cells. Cells were treated with Tm for 0, 2, 4, 8, and 16 h. IRE1 activity in both cell lines was examined by monitoring IRE1 phosphorylation and XBP1s induction over time. (H) Quantification of IRE1 phosphorylation levels and XBP1s induction from (G). Both WT and LAMP2A KO cells showed comparable kinetics of IRE1 phosphorylation and XBP1 induction, further confirming that IRE1 activity attenuation occurs independently of CMA.

**Figure S10.**
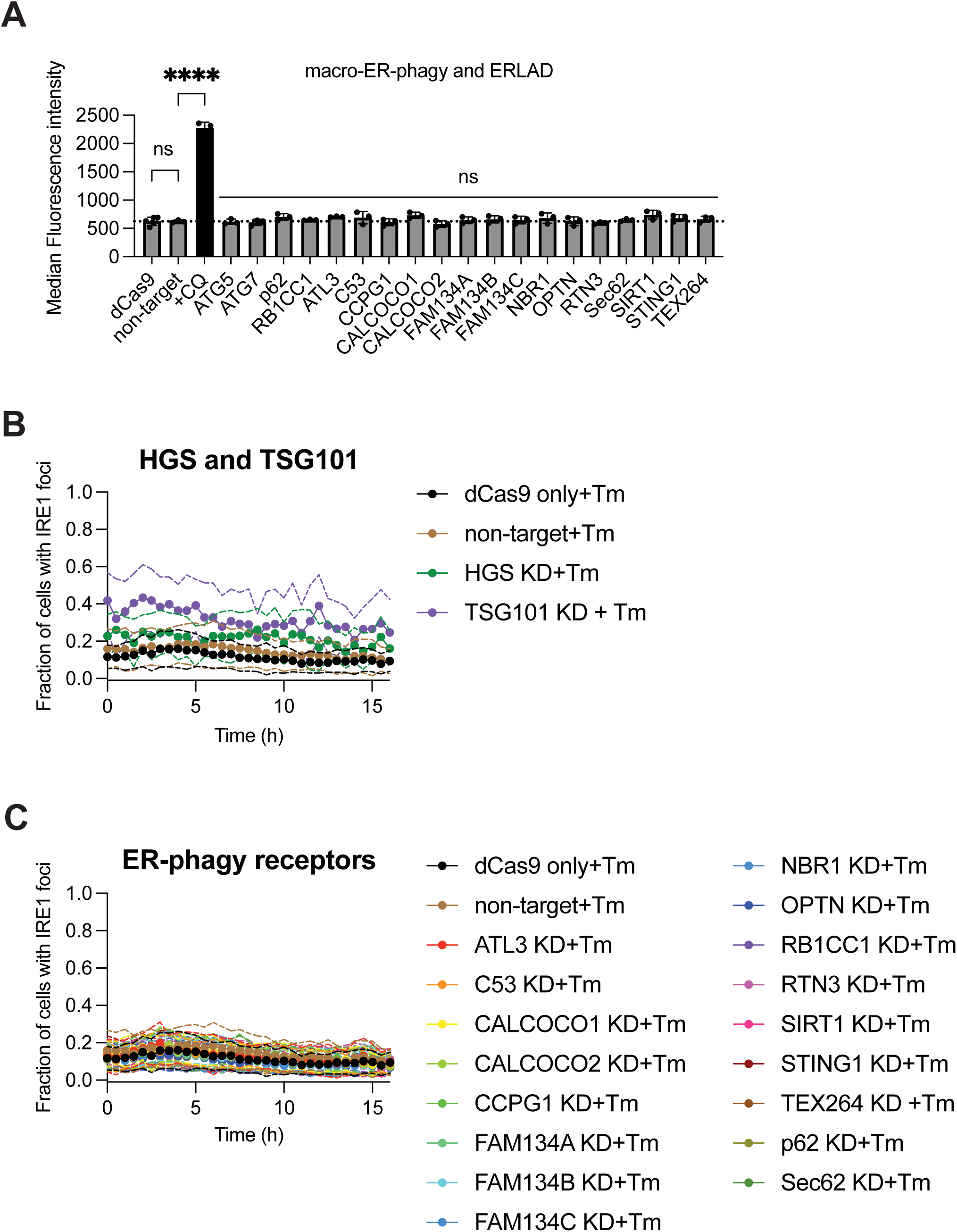
(A) Comparison of median IRE1-mNeonGreen fluorescence intensity upon knockdown (KD) of macro-ER-phagy- and ERLAD-related genes. Key genes mediating macro-ER-phagy and ERLAD were systematically silenced using the dCas9-KRAB CRISPRi approach. Following a 16 h Tm treatment, IRE1-mNeonGreen levels under each KD condition were evaluated against non-targeting (non-target) guide and dCas9-only (dCas9) controls with the same treatment. Non-targeting guide cells co-treated with Tm and CQ for 16 h served as the positive control (+CQ). While the positive control (+CQ) exhibited a highly significant accumulation of IRE1-mNeonGreen, no significant fluorescence increase was observed in any of the macro-ER-phagy or ERLAD-related gene KDs compared to the non-targeting guide condition. P-values were calculated using a two-tailed Student’s t-test against the non-targeting guide control group. (Error bars indicate SEM from n=3 independent experiments) (ns: not significant; **** p<0.0001). (B) Dynamics of IRE1 foci formation across ESCRT gene knockdown backgrounds. Live-cell imaging analysis of IRE1-mNeonGreen foci in cells depleted of HGS orTSG101. Under Tm treatment, control cells exhibit a foci peak at ∼3.5 hours (∼20% of cells) that progressively resolves by 16 hours. In contrast, cells depleted of HGS or TSG101 exhibit elevated foci accumulation and significantly delayed resolution kinetics, demonstrating that these ESCRT components are actively required for IRE1 foci clearance. (Error bars indicate SD from n=3 independent experiments.) (C) Dynamics of IRE1 foci formation across ER-phagy receptor knockdown backgrounds. Live-cell imaging analysis of IRE1-mNeonGreen foci in cells depleted of various ER-phagy receptors. Under Tm treatment, IRE1-mNeonGreen foci peak at ∼3.5 hours (∼20% of cells) and progressively resolve, returning to baseline by 16 hours. Notably, cells with ER-phagy receptor knockdowns exhibit nearly identical foci formation propensity and resolution kinetics compared to control cells, indicating that these classical receptors are not involved in IRE1 foci clearance. (Error bars indicate SD from n=3 independent experiments.)

**Figure S11.**
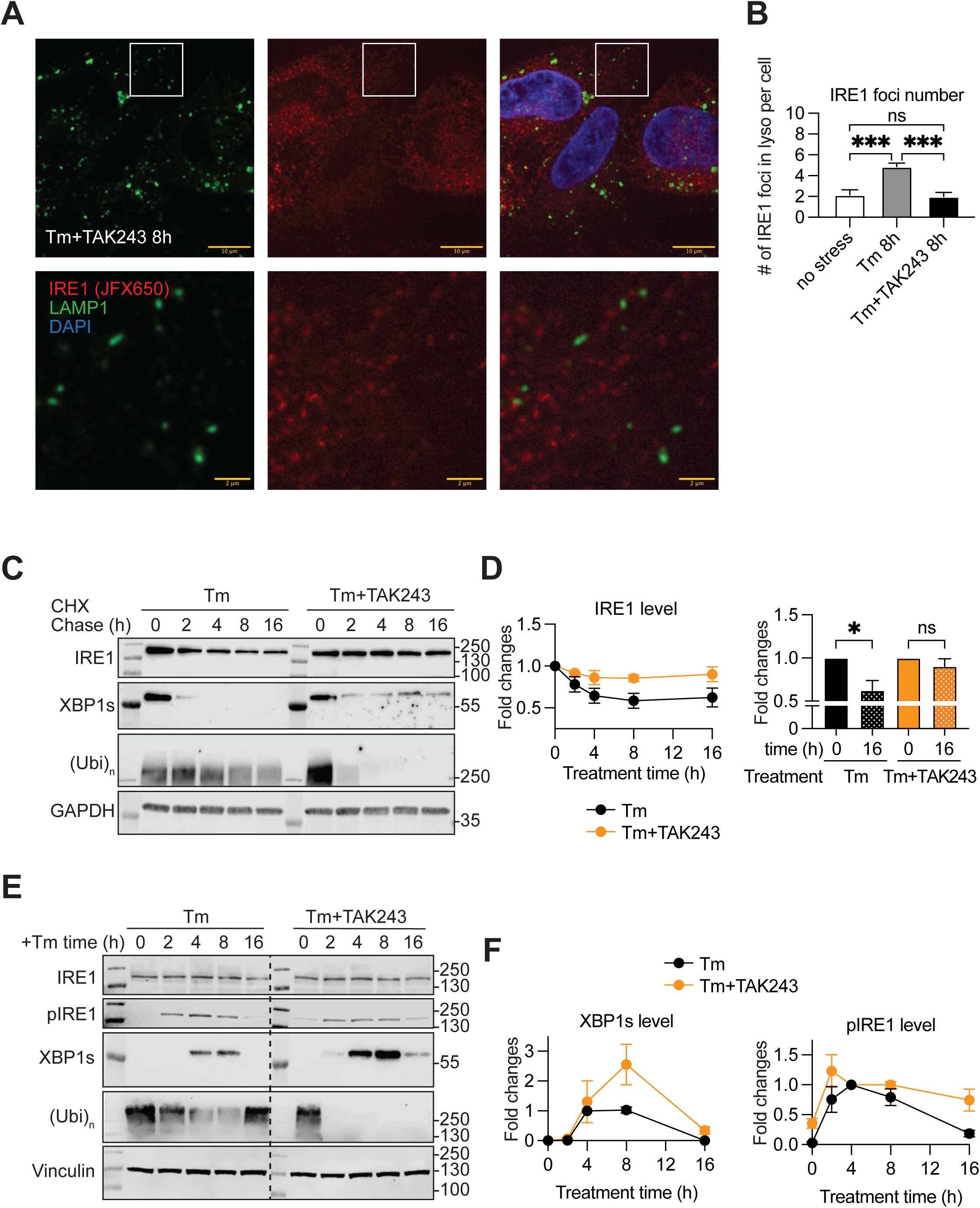
(A) Lack of co-localization between endogenous IRE1 and lysosomes during combined Tm and TAK243 treatment. Representative immunofluorescence images of cells expressing endogenous IRE1-HaloTag labeled with JFX650 prior to fixation. Following 8 h of co-treatment with Tm and TAK243, the IRE1 signal exhibits no significant co-localization with LAMP1-positive lysosomes. Scale bars: 2 μm. (B) Quantification of endogenous IRE1 foci within lysosomes across treatment conditions. The number of lysosomal IRE1 foci in cells co-treated for 8 h with Tm and TAK243 remains comparable to that of non-stressed control cells. Data for non-stressed and 8 h ER stress conditions are adapted from Fig. 1J. (Error bars indicate SEM from n=3 independent experiments, each with 3 technical replicates.) (C) Inhibition of ubiquitylation leads to accumulation of ER stress-induced endogenous IRE1 degradation. Cells were first subjected to Tm to induce ER stress for 4 hours before the addition of CHX to chase IRE1 levels in the presence or absence of the E1 activating enzyme inhibitor TAK243. (D) Quantification of IRE1 level from (C). Under ER stress, IRE1 protein levels accumulated upon treatment with TAK243, whereas with Tm treatment alone, IRE1 gradually degraded over time, indicating that IRE1 degradation requires ubiquitylation. (Error bars indicate SD from n=3 independent experiments) (ns: not significant; * p<0.05) (E) Ubiquitylation is essential for endogenous IRE1 activity attenuation. Cells were treated with Tm, TAK243, or a combination of both (Tm+TAK243) for 0, 2, 4, 8, and 16 h. Both XBP1s induction and IRE1 phosphorylation are sustained when cells are co-treated with Tm and TAK243. (F) Quantification of IRE1 phosphorylation level and XBP1 induction from (E). Inhibition of the E1 activating enzyme during ER stress led to sustained IRE1 phosphorylation and XBP1 induction, whereas treatment with Tm alone showed normal attenuation over time. (Error bars indicate SD from n=3 independent experiments)

**Figure S12.**
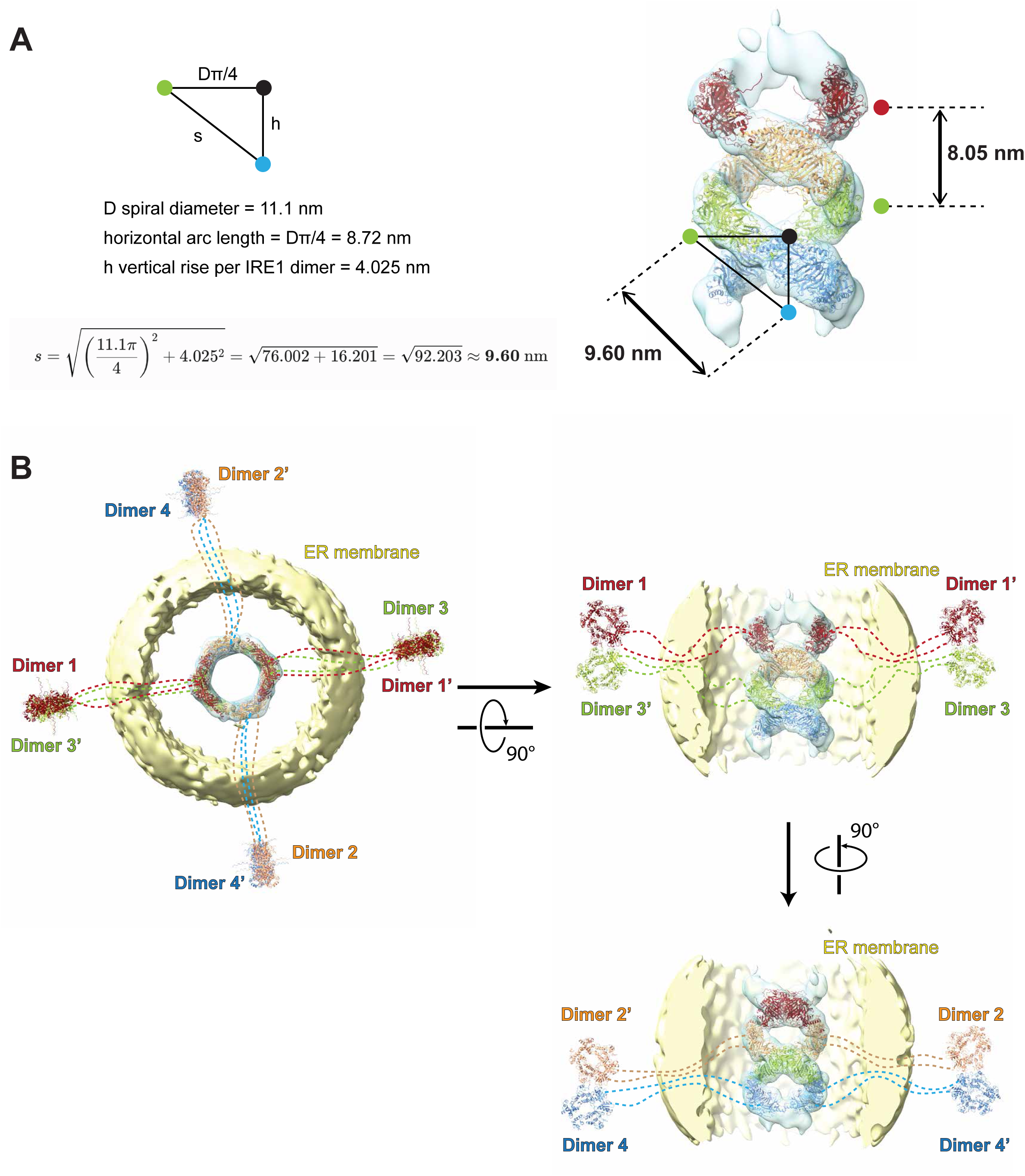
(A) The distance between adjacent IRE1 lumenal domains within the same strand (9.6 nm) and the inter-strand distance between two aligned IRE1 lumenal dimers (8.1 nm). (B) Structural model of tetrameric IRE1 cytosolic domain assemblies formed via inter-strand interactions.

## Material and methods

### Cell culture

All cells were grown in DMEM (or FluoroBrite DMEM for imaging experiments) with high glucose supplemented with 10% FBS, 2 mM GlutaMax. Cells were incubated at 37°C, 5% CO2. All cell lines tested negative for mycoplasma contamination.

Unless otherwise specified, pharmacological agents were used at the following final concentrations: 0.5 μg/mL doxycycline, 5 μg/mL Tm, 100 μM CQ, 10 μM MG132, 100 nM Wortmannin, 5 mM 3-MA, 0.1 μM RocA, 1 μM Sec61-IN-1, 500 nM TAK243, 100 μg/mL CHX.

### 3HA-VPS4A mRNA transfection

3HA-VPS4A-T2A-mCherry wild-type and E228Q mRNA (GeneScript) were transfected using Lipofectamine MessengerMAX per the manufacturer’s protocol. Twenty-four hours post-transfection, cells were trypsinized, re-plated into 6-well plates or 96-well plates, and allowed to adhere (overnight) prior to subsequent experimental treatments.

### Live-cell imaging

Cells were seeded at a density of 15,000 cells/well into 96-well imaging plates and treated overnight with 0.5 μg/mL doxycycline to induce expression. The following day, the culture medium was replaced with FluoroBrite DMEM supplemented with 10% FBS and 2 mM GlutaMAX. Live-cell imaging was performed using a Nikon Ti2 inverted microscope equipped with a Yokogawa CSU-W1 spinning-disk confocal unit, controlled using Micro-Manager (v2.0), equipped with an environmental incubation chamber maintained at 37 °C, 5% CO2, and controlled humidity. After subsequent treatments, images were acquired every 30 min over a 16 h time course.

### Live-cell imaging analyses

Images were processed in ZEISS arivis Pro software with some custom python extensions. All images were clipped at 0.1-99.9% and Max projections were generated for all timepoints. The cells were segmented on the 561nm channel with the CPSAM model (cell diameters 37.5um, 1-99% normalization, flow threshold 0.4). The IRE1 foci were segmented with the Blob Finder operator in the 488nm channel (particle diameter 1.3um, probability threshold 20%). The number of cells containing at least 1 particle were quantified and normalized to the total number of cells in the corresponding field of view and timepoint.

### Fixed-cell immunofluorescence and confocal microscopy

U2OS IRE1-Halo cells were seeded at a density of 15,000 cells/well into 96-well optical imaging plates. The following day, cells were pulsed with 200 nM Janelia Fluor 650 (JFX650) HaloTag ligand in complete medium for 30 min at 37 °C, followed by two washes with fresh culture medium. Cells were then subjected to indicated experimental treatments across a time course of 0, 2, 4, 8, and 16 h. To capture total remaining or newly synthesized pools prior to harvest, cells were re-incubated with 200 nM JFX650 ligand in complete medium for 30 min at each specified endpoint. Following labeling, cells were washed twice with DPBS and fixed with 4% paraformaldehyde for 10 min at room temperature.

Fixed samples were washed twice with DPBS, permeabilized, and blocked simultaneously using blocking buffer (0.1% saponin and 10% FBS in DPBS) for 1 h at room temperature, followed by incubation with primary antibodies overnight at 4 °C. The following day, cells were washed three times with wash buffer (10% FBS in DPBS) and incubated with fluorophore-conjugated secondary antibodies diluted in blocking buffer for 1 h at room temperature protected from light. After three final washes with DPBS, cells were maintained in DPBS at 4 °C until imaging.

Confocal micrographs were acquired on an inverted Nikon Eclipse Ti2 microscope equipped with a Yokogawa CSU-W1 SoRa spinning-disk confocal unit and controlled via Micro-Manager software (v2.0).

### Confocal imaging analyses

All imaging experiments were conducted across at least three independent biological replicates. For each experiment, acquisition parameters were held constant across all conditions.

Quantitative image analysis was performed in Fiji/ImageJ. Following uniform background subtraction and Gaussian filtering (σ=1.00 pixel), two-channel composite images (IRE1-Halo and LAMP1) were subjected to color thresholding. Colocalized puncta were identified and gated based on overlapping red and green signals (yellow channel). The segmented colocalized objects were quantified using the Analyze Particles tool applying uniform size and circularity criteria across all conditions. The resulting puncta counts were normalized to the total number of cells per field of view.

### Immunoprecipitation of IRE1-mNeonGreen

U2OS cells expressing dox-inducible IRE1-mNeonGreen (5×10^6^ cells) were seeded in 10 cm dishes and induced with 0.5 µg/mL doxycycline overnight. Cells were then subsequently treated with 5 µg/mL Tm for 0, 2, 4, 8, or 16 h. At each time point, the culture medium was aspirated, and cells were washed with DPBS before harvesting. Cell pellets were lysed in 1 mL of ice-cold lysis buffer (50 mM Tris-HCl pH 7.5, 150 mM NaCl, 1% Triton X-100, supplemented with protease and phosphatase inhibitor cocktail; Thermo Scientific, A32959). Cell lysates were clarified by centrifugation at 16,000x*g* for 10 min at 4 °C, and supernatant aliquots were saved as input controls.

Total protein concentration was quantified using a bicinchoninic acid (BCA) protein assay kit (Thermo Scientific, PI23227) according to the manufacturer’s instructions. For co-immunoprecipitation, 1 mg of clarified total protein per condition was incubated with 30 µL of pre-equilibrated mNeonGreenTrap magnetic agarose beads under gentle rotation for 3 h at 4 °C. The beads were washed with wash buffer (50 mM Tris-HCl pH 7.5, 300 mM NaCl, 0.1% Triton X-100, with protease and phosphatase inhibitor cocktail) two times. Bound proteins were eluted by boiling in the 1× SDS sample buffer containing DTT. Protein samples were resolved by SDS-PAGE, transferred onto nitrocellulose membranes, and analyzed by standard immunoblotting techniques.

Protein bands were visualized by enhanced chemiluminescence or direct fluorescence and quantified using an Odyssey Li-Cor Imaging System.

### TUBE2-IP

U2OS cells expressing dox-inducible IRE1-mNeonGreen (5×10^6^ cells) were seeded in 10 cm dishes and induced with 0.5 µg/mL doxycycline overnight. Cells were then subsequently treated with 5 µg/mL Tm for 0, 2, 4, 8, or 16 h. At each time point, the culture medium was aspirated, and cells were washed with DPBS before harvesting. Cell pellets were lysed in 1 mL of ice-cold lysis buffer (50 mM Tris-HCl pH 7.5, 150 mM NaCl, 1% Triton X-100, 10 mM NEM, supplemented with protease and phosphatase inhibitor cocktail; Thermo Scientific, A32959). Cell lysates were clarified by centrifugation at 16,000x*g* for 10 min at 4 °C, and supernatant aliquots were saved as input controls.

Total protein concentration was quantified using a bicinchoninic acid (BCA) protein assay kit (Thermo Scientific, PI23227) according to the manufacturer’s instructions. For co-immunoprecipitation, 1 mg of clarified total protein per condition was incubated with 50 µL of pre-equilibrated TUBE2 magnetic agarose beads under gentle rotation for 3 hours at 4 °C. The beads were washed with wash buffer (50 mM Tris-HCl pH 7.5, 300 mM NaCl, 0.1% Triton X-100, 10 mM NEM, with protease and phosphatase inhibitor cocktail) two times. Bound proteins were eluted by boiling in 1× SDS sample buffer containing DTT. Protein samples were resolved by SDS-PAGE, transferred onto nitrocellulose membranes, and analyzed by standard immunoblotting techniques.

Protein bands were visualized by enhanced chemiluminescence or direct fluorescence and quantified using an Odyssey Li-Cor Imaging System.

### Pulse chase assay

U2OS cells endogenously expressing IRE1-Halo (0.8×10^6^ cells) were seeded in 6-well dishes.

To accurately monitor IRE1 turnover under no stress condition, the following day, protein synthesis was inhibited by pre-treating cells with 100 µg/mL CHX prior to experimental manipulation. Cells were then treated with either DMSO, 100 µM CQ, or 10 µM MG132, across a 16-hour time course (0, 2, 4, 8, or 16 h). At each indicated time point, the culture medium was aspirated, and cells were washed with ice-cold DPBS. Cells were lysed directly in-well using 100 µL of RIPA buffer supplemented with protease and phosphatase inhibitor cocktail (Thermo Scientific, A32959).

To accurately monitor IRE1 turnover under stress, cells were pre-stressed prior to translational arrest, as simultaneous co-treatment with Tm and CHX prevents the accumulation of newly synthesized unfolded proteins required to trigger IRE1 activation. Cells were treated with 5 µg/mL Tm alone, or co-treated with Tm and either 100 µM CQ or 10 µM MG132, for 4 hours to fully activate IRE1. Subsequently, 100 µg/mL CHX was added to arrest new protein synthesis, defining the t=0 time point. Cells were then harvested across a time course (0, 2, 4, 8, and 16 h post-CHX addition). At each indicated time point, the culture medium was aspirated, cells were washed with ice-cold DPBS, and lysates were prepared directly in-well using 100 µL of RIPA buffer supplemented with protease and phosphatase inhibitor cocktail (Thermo Scientific, A32959). Lysates were clarified by centrifugation at 11,000×*g* for 15 min at 0 °C.

Total protein concentration was quantified using a bicinchoninic acid (BCA) protein assay kit (Thermo Scientific, PI23227) according to the manufacturer’s instructions. Protein samples (15– 30 µg per lane/condition) were loaded and resolved by SDS-PAGE, transferred onto nitrocellulose membranes, and analyzed by standard immunoblotting procedures to evaluate IRE1 activity and level.

### IRE1 attenuation assay

U2OS cells endogenously expressing IRE1-Halo (0.8×10^6^ cells) were seeded in 6-well dishes. Next day, cells were then subsequently treated with 5 µg/mL Tm for 0, 2, 4, 8, or 16 h. At each time point, the culture medium was aspirated, and cells were washed with DPBS. Each well of cells was lysed with 100 µL lysis buffer (RIPA buffer supplemented with protease and phosphatase inhibitor cocktail; Thermo Scientific, A32959).

Total protein concentration was quantified using a bicinchoninic acid (BCA) protein assay kit (Thermo Scientific, PI23227) according to the manufacturer’s instructions. Protein samples (15– 30 µg per lane/condition) were loaded and resolved by SDS-PAGE, transferred onto nitrocellulose membranes, and analyzed by standard immunoblotting procedures to evaluate IRE1 activity and level.

### CRISPRi knockdown

Lentivirus Production and Cell Transduction Lentiviral particles were produced using the Mirus Bio TransIT-VirusGEN® LV Transfection Kit with minor modifications to the manufacturer’s protocol. Briefly, LentiX-293T cells (5×10^5^ cells/well) were seeded in 6-well plates and co-transfected with a plasmid mixture comprising 1 μg sgRNA lentiviral vector, 0.25 μg pMD2.G (Addgene #12259), and 0.75 μg psPAX2 (Addgene #12260). The plasmid mixture was added into 200 μL VirusGEN® LV complex formation solution. After mixing, 6 μL of VirusGEN® LV reagent was added into the diluted DNA mixture. The mixture was incubated at room temperature for 15-30 mins before adding into the cells. The next day, 200 μL of VirusGEN® LV enhancer was added to each well. After incubation for an additional of 24-43 hours, culture supernatants containing viral particles were harvested (48 h post-transfection) and clarified through a 0.45 μm filter.

For viral transduction, U2OS IRE1-mNeonGreen cells stably expressing dCas9-KRAB/mCherry were seeded in 6-well plates in the presence of 8 μg/mL polybrene and transduced with 100 μL of viral supernatant per gRNA construct (2 guides per gene; sequences adapted from PMID:36576240) (*1*). Spinoculation was performed by centrifuging the plates at 1,000×*g* for 1 h at 30 °C. At 48 h post-transduction, cells were selected with 2 μg/mL puromycin for at least 3 days and subsequently recovered in complete growth medium for an additional 2 days. Selected cells were trypsinized, re-plated in 6-well or 96-well plates, and allowed to adhere prior to downstream assays. All functional experiments were conducted within 2 weeks of transduction.

### siRNA knockdown

Transient knockdowns were performed using ON-TARGETplus SMARTpool siRNAs purchased from Horizon Discovery. Cells were transfected with target-specific or non-targeting control siRNAs using Lipofectamine RNAiMAX transfection reagent (Thermo Fisher Scientific) according to the manufacturer’s protocol. Forty-eight hours post-transfection, cells were trypsinized, re-plated into 6-well plates or 10 cm dishes, and allowed to adhere prior to subsequent experimental treatments.

### Flow cytometry analyses

U2OS cells expressing dox-inducible IRE1-mNeonGreen were seeded in 96-well plates and treated with 0.5 µg/mL doxycycline overnight. ER stress was subsequently induced by adding 5 µg/mL Tm for 16 h. Cells were washed with DPBS, trypsinized, and transferred to V-bottom 96-well plates. Following centrifugation (200x*g*, 4°C, 10 min), the culture medium was aspirated, and the cell pellets were washed with DPBS. Cells were fixed with 2% paraformaldehyde in DPBS for 10 min at room temperature, centrifuged, and washed again with DPBS to remove residual fixative. Pellets were resuspended in 150 µL DPBS prior to analysis. Flow cytometry was performed on an Attune NxT Flow Cytometer, recording 10,000 events per sample. Data were analyzed using FlowJo software. Singlets were gated based on forward and side scatter parameters, and the median fluorescence intensity (MFI) of mNeonGreen was calculated for the live single-cell population.

### KO cell lines generation

To generate ATG5 and ATG7 KO cell lines, U2OS cells were co-transfected with target-specific CRISPR/Cas9 KO plasmids and corresponding HDR plasmids (Santa Cruz Biotechnology) using Nucleofection according to the manufacturer’s instructions. Two days post-transfection, stable transfectants were selected with 2 µg/mL puromycin for 2–4 days until un-transfected control cells were completely cleared. To excise the puromycin resistance cassette, pooled stable cells were transfected with Cre-T2A-mGFP mRNA (Creative Biogene, PMRNL-0010) using Lipofectamine MessengerMAX per the manufacturer’s protocol. Twenty-four hours post-transfection, single GFP-positive cells were isolated by fluorescence-activated cell sorting (FACS) into 96-well plates for clonal expansion. Knockout validation was confirmed by Western blot analysis.

To generate LAMP2A KO cell lines, U2OS cells were co-transfected with two LAMP2A ribonucleoprotein (RNP) complexes with sgRNA (sgRNA1: ACUUCCUAACACGCAUAUUU, and sgRNA2: UUGGGUCUGUAUCAUCCCUA, from IDT) via nucleofection according to the manufacturer’s instructions (*2*). Two days post-transfection, single cells were sorted into 96-well plates for clonal expansion. Knockout validation was confirmed by Western blot and immunofluorescence analysis.

### Lyso-IP

Lysosomes were isolated from U2OS IRE1-Halo cells stably expressing 3×HA-TMEM192 using Lyso-IP. Cells were cultured in 15 cm dishes and treated the following day with 5 μg/mL tunicamycin (Tm) for 8 or 16 h. To block intralysosomal protein degradation, 100 μM CQ was added 1 h prior to cell harvest. Cells were washed with ice-cold PBS, harvested and resuspended in 1 mL of KPBS buffer (136 mM KCl, 10 mM KH2PO4, pH 7.25) containing a protease and phosphatase inhibitor cocktail (Thermo Scientific, #A32959).

Cells were mechanically homogenized using a Dounce homogenizer to maintain organelle integrity. Post-nuclear supernatants were isolated by low-speed centrifugation at 1,000×*g* for 5 min at 4 °C. The lysosome-containing supernatant was incubated with anti-HA magnetic beads (Thermo Fisher Scientific, #88836) for 1 hour at 4 °C with gentle rotation. Beads were rapidly washed with ice-cold KPBS, and lysosome-enriched fractions were eluted in 100 μL of 1× Laemmli sample buffer containing DTT for subsequent immunoblotting analysis.

### *XBP1* mRNA splicing assay

To measure *XBP1* mRNA splicing, total RNA was isolated using the Direct-zol™ RNA Miniprep Plus kit (Zymo Research) according to the manufacturer’s protocols. The yield and the purity of RNA were determined by the spectrophotometer NanoDrop 2000. For RT-PCR analyses, 1 μg of RNA was converted to cDNA using the QuantiTect Reverse Transcription Kit (Qiagen). The cDNA was diluted 1:25 in the PCR reaction tube and the PCR was performed using Promega Go Taq (NEB). *XBP1* mRNA was amplified using the following primer pairs: *XBP1* Forward: 5’-TTACGAGAGAAAACTCATGGCC-3’; *XBP1* Reverse: 5’-GGGTCCAAGTTGTCCAGAATGC-3’.

*GAPDH* mRNA was amplified using the following primer pairs: *GAPDH* Forward: 5’-ACCACAGTCCATGCCATC-3’; *GAPDH* Reverse: 5’-TCCACCCTGTTGCTG-3’. The PCR conditions used were as follows: Step 1: 94 °C - 3 minutes; Step 2: 94 °C - 30s; Step 3: 55 °C - 30s; Step 4: 72 °C - 30s; Step 5 - 72 °C - 7 minutes. Steps 2, 3 and 4 were repeated for 35 cycles. The amplified products were separated on a 3% TAE-agarose gel containing SYBR-Safe dye.

The gels were imaged using a BioRad ChemiDoc gel apparatus system, and images were resized to enhance *XBP1*u and *XBP1*s band separation. For quantification, image analysis was performed using Fiji (ImageJ). Before quantification, background correction was applied, and a defined Region of Interest (ROI) was selected for each lane, encompassing all bands (spliced, unspliced, and hybrid - marked as * in the figure panels). The intensity was calculated for each band, and the percentage of spliced *XBP1* (*XBP1s*) was determined as follows: [(*XBP1*s + ½ *XBP1*h) / (*XBP1*s + *XBP1*u + *XBP1*h)] x 100. The *XBP1* hybrid band is a slower-migrating band that represents a hybrid DNA molecule. One strand of the hybrid is the unspliced (*XBP1*u) and the other is the spliced (*XBP1*s) form of the transcript, formed during the PCR reaction itself.

### Incucyte setup and analysis

Cells were seeded in 96-well plates at a density of 10,000 cells per well and incubated overnight to allow for adherence. The following day, the culture media was replaced with treatment media containing either vehicle control or tunicamycin. To monitor cell death in real-time, Incucyte® Cytotox NIR Dye (1:1000 dilution) was added directly to the treatment media. The plate was placed into the Incucyte® Live-Cell Analysis System (housed within a humidified CO₂ incubator), and Near-Infrared (NIR) fluorescence intensity was captured at 1-hour intervals throughout the duration of the experiment.

For data analysis and quantification, Images were processed using the Incucyte® software via cell-by-cell analysis. To quantify cell death, a subanalysis was performed to differentiate viable and dead populations, where dead cells were defined as objects with an NIR signal intensity ≥ 0.1417, and the total count of identified objects per well at each time point is defined as total cells. The percentage of cell death was calculated as the ratio of NIR-positive (“Dead”) cells to the total cell count. Data points are expressed as the mean, with standard error of the mean (SEM) representing the variance across four technical replicates (n = 4) per condition

### TEM Grid Micropatterning Protocol

SiO2 Au 200-400 mesh grids R2/2 (Quantifoil) were micropatterned using the Alveole PRIMO maskless photopatterning system to create defined cell adhesion regions centered within the EM grid squares. Grids were first subjected to glow discharge (60 sec at 0.39 mBar) with the substrate side facing up to enhance surface reactivity. Following glow discharge, grids were coated with 0.01% (w/v) poly-L-lysine (PLL; Gibco Cat# A3890401) at 10-20 µL per grid and incubated for 60 minutes at room temperature. Grids were then washed three times with 0.1 M HEPES buffer (pH 8.5) to remove excess PLL. To create a cell-repellent background, grids were treated with mPEG-succinimidyl valerate (mPEG-SVA; Laysan Bio Cat# MPEG-SVA-10K-5GR) freshly reconstituted at 100 mg/mL in 0.1 M HEPES pH 8.5 and applied at 20-50 µL per grid for 60 minutes, protected from light. After PEGylation, grids were washed three times with deionized water and stored wet at 4°C until patterning could occur. For micropatterning, grids were treated with PLPP gel (Alveole) diluted 1:6 in 100% ethanol (5 µL per grid) and air-dried on a glass coverslip. Micropatterning was performed on a Nikon Ti2 microscope equipped with the PRIMO system using a Nikon S Plan Fluor ELWD 20x/0.45 objective, controlled via Micro-Manager (v2.0) and Leonardo (v5.2) software. Daily patterning calibrations were performed at 20x magnification. Using the EM grid micropatterning module within Leonardo, square patterns were added to each grid square. A 30 mJ/mm^2 dose was used to photoactivate the water-soluble photoinitiator (PLPP gel) and ablate the set digital pattern design on the grid surface. Following micropatterning, EM grids were released from the glass coverslip with 20-100 µL water, then washed by submersion in 50 mL water using forceps, and air-dried or wicked against filter paper. Dry grids were stored dry at 4C until cell seeding. Prior to seeding cells, grids were sterilized by submersion into 70% ethanol, then equilibrated in cell media.

### CryoEM sample preparation

Micropatterned gold grids with a silicon dioxide support film (Au/SiO2 Quantifoil, 200 mesh, R2/2) and a 35 mm glass-bottom imaging dish were coated with 50 μg/mL rat tail collagen in DPBS for 10 min at room temperature. Following aspiration of the collagen solution from the dish, coated grids were rinsed sequentially through six successive drops of DPBS and placed silicon dioxide support film-side up in the dish.

U2OS cells stably expressing IRE1-mNeonGreen were seeded at a density of 1×10^5^ cells/mL (2 mL total volume) and cultured overnight. The following day, cells were treated with either 5 μg/mL Tm alone or co-treated with 5 μg/mL Tm and 100 μM CQ for 8 h. During the final 30 min of incubation, cells were stained with 200 nM Lipid-Blue. Prior to plunge freezing, grids were rinsed in DPBS to remove excess fluorophore and residual medium. Grids were backside-blotted for 3, 5, or 7 sec inside a humidity-controlled chamber, and rapidly vitrified in liquid ethane using a Leica EM GP2 plunge freezer.

### 3D correlative serial cryo-FIB/SEM volume imaging

Sample grids were clipped into Autogrids and loaded into a Hydra Bio PFIB dual-beam instrument (Thermo Fisher Scientific) using a standard 35° pre-tilted holder. Target cells were identified using the instrument’s integrated fluorescence light microscope. A thin conductive platinum (Pt) layer was ion sputtered onto the sample surface, followed by deposition of an organometallic Pt condensate using a gas injection system (GIS) to form an approximately 500 nm-thick protective layer.

For serial FIB/SEM volume imaging, samples were tilted such that the grid was perpendicular to the focused ion beam. Automated data acquisition was performed using Auto Slice & View 5 (Thermo Fisher Scientific). Cells were milled with an argon ion beam at 30 kV and 200 pA, with a slice thickness of 30 nm. SEM images were acquired at 1.4 kV and 13 pA in immersion mode using a TLD-SE detector. A 5 × 5 nm pixel size and a dwell time of 100 ns with 150-line integrations were used to optimize imaging signal to noise ratio and minimize charging artifacts.

### 3D correlative cryo-FIB milling

Sample grids were clipped into Autogrids and loaded into an Arctis cryo-plasma FIB (Thermo Fisher Scientific) for automated lamella preparation. The workflow was executed using the Arctis WebUI (Thermo Fisher Scientific). Grids were coated with an ion-sputtered metallic Pt layer followed by deposition of an organometallic Pt layer via the GIS. Targeted IRE1-mNeonGreen foci were identified using the integrated fluorescence light microscope and subsequently subjected to automated lamella preparation using Xe⁺ ions. The final lamella thickness was set to 180 nm for the polishing step. The Lipid-Blue channel was imaged for later correlative light and electron microscopy (CLEM) registration, and CD63-RFP channel was also recorded.

### Cryo-ET data acquisition

Tilt series were acquired on a Krios G4 transmission electron microscope equipped with a Selectris X energy filter and a Falcon 4i direct electron detector (Thermo Fisher Scientific). Data collection was performed using a dose-symmetric tilt scheme with TEM Tomography 5 software (Thermo Fisher Scientific). A tilt range of ±60° was used with 2° increments, starting at −12° to compensate for the lamella milling angle. Data were acquired in EER mode on the Falcon 4i with a nominal pixel size of 3.04 Å and a total electron dose of 3.4 e⁻/Å² per tilt. A 10 eV energy filter slit was used throughout data collection. Regions of interest were manually selected based on correlative fluorescence and TEM search maps, targeting GFP-IRE1 foci.

### Cryo-electron tomography

#### Pre-processing

Frame-series were pre-processed using WarpTools (warp-v2.0.0dev36) (3, 4) and the resultant tilt-series aligned by patch-tracking using Etomo (IMOD-v5.2.2) (5). CTF-corrected tomograms and half-tomograms were reconstructed using WarpTools at a nominal pixel size of 10 Å and denoised using either IsoNET-v0.3 (6) or IsoNET-v2.0.0beta (7) without additional CTF-correction, respectively. Membrane features in the tomograms were segmented using membrain2-v0.0.10 (8) using the pre-trained model MemBrain_seg_v10_beta.ckpt and further refined manually using ChimeraX-v1.9 (8, 9).

Subtomogram analysis

To assess the data quality and improve the alignment of the Tm+CQ tilt-series containing IRE1 polymers, subtomogram analysis was first performed on the 80S particles. Template-matching against 10 Å/pixel tomograms reconstructed with WarpTools was performed using EMD-2938 and pytom-match-pick-v0.12.1 (10) with a default false-positive rate of one per tomogram. The initial 2623 picks were reconstructed using WarpTools at 10 Å per pixel and aligned to an estimated resolution of 20 Å using RELION-v3.1.4 (11, 12). The metadata was then imported at the nominal pixel size of 3.04 Å for further refinement into MTools (3, 13). Refinement of particle poses, tilt-series geometry, and image weights were iteratively refined to obtain a map at an estimated resolution of about 8.5 Å. The above procedure was repeated using the resultant map as the template-matching reference on updated tomograms. In the second round, the false-positive rate was set to 20 per tomogram which resulted in 3926 putative particle picks. Subtomograms at 10 Å per pixel were aligned in RELION-v3.1.4 and then subjected to reference-free 3D-classification without alignment to remove false-positives which resulted in 3358 retained particles. The retained particles were again imported for further refinement with MTools, which resulted in a final map at a nominal resolution of 8 Å. The pixel size was then calibrated against a simulated map from PDB-8QOI, which indicated a calibrated pixel size of 2.91 Å and thus a final estimated map resolution of approximately 7.7 Å.

For subtomogram analysis of IRE1 polymers, polymers were manually traced in IsoNET2-augmented tomograms using 3dmod (IMOD-v5.2.2) (5). Manually traced points were imported into Dynamo-v1.1.557 (14) and used to generate filament models with 10 Å spacing. Subtomograms were cropped using a 320 Å side-length from 10 Å per pixel tomograms reconstructed with WarpTools, which resulted in 6678 initial subtomograms. A smooth, cylindrical reference was generated from azimuth-randomization and averaging of the unaligned subtomograms. The subtomograms were subsequently aligned to the smooth reference using 45° aperture cones sampled at a 7.5°-step, allowing up to 4 pixel shifts, and an adoc lowpass-filter of 50 Å for 20 iterations. The resultant map resembled a double-helix and was used as a reference to align the subtomograms for one iteration as before but now with a 5°-step used for angular searches. Subtomograms were dereplicated using a distance threshold of 35 Å, which resulted in 2244 retained subtomograms. Metadata was converted for extraction with WarpTools using dynano2m (15). Subtomograms were reconstructed using an approximately 350 Å side-length and pixel size of 2.91 Å.

#### Tomogram segmentation

Membranous features of the tomograms were segmented using membrain2-v0.0.10 82 using the pre-trained model MemBrain_seg_v10_beta.ckpt. The segmented map was colored using UCSF ChimeraX.

#### Model building and refinement

An initial structural model of the tetrameric human IRE1 luminal domain was generated with AlphaFold3 using the luminal domain sequence (residues 19–443). The resulting predicted assembly was evaluated and chosen based on consistency with known interface-disrupting mutations (K121Y and 359WLLI362-to-GSGS) known to abolish IRE1 clustering and foci formation.

Two adjacent copies of the selected tetramer model were initially rigid-body docked into the cryo-EM density corresponding to a single strand of the helical IRE1 assembly using the fitmap tool in UCSF ChimeraX. To avoid overfitting against the low-resolution map envelope while accommodating hinge flexibility, the fitted coordinates were subsequently refined into the density map using ISOLDE within ChimeraX under heavy structural restraints. Strong structural restraints and a low map weight preserved domain folds, restricting conformational relaxation strictly to inter-domain hinge movements. Map-to-model agreement was quantified by calculating the cross-correlation coefficient (CCC) in ChimeraX. Prior to refinement, the cross-correlation between the atomic model and the density map was 0.8095. Real-space refinement using ISOLDE increased this value to 0.9507.

Structural figures and density map overlays were generated using UCSF ChimeraX.

#### Antibodies

| **Target** | **Catalog** | **Species** | **dilution** | **Molecular Weight** | **primary antibody solution** | **secondary antibody solution** |
|---|---|---|---|---|---|---|
| ATG5 | CST D5F5U | rabbit | 1:1000 | 32kDa - show ~50kDa | 5% milk in TBST | 5% milk in TBST |
| ATG7 | CST D12B11 | rabbit | 1:1000 | 78kDa | 5% milk in TBST | 5% milk in TBST |
| XBP1s | CST E9V3E | rabbit | 1:1000 | ~70kDa | 5% milk in TBST | 5% milk in TBST |
| IRE1 | CST 14C10 | rabbit | 1:1000 | ~130kDa | 5% milk in TBST | 5% milk in TBST |
| pIRE1 | PA5-85738 | rabbit | 1:1000 | ~130kDa | 5% BSA in TBST | 5% BSA in TBST |
| LAMP2A | Abcam ab240018 | rabbit | 1:1000 | ~110kDa | 5% milk in TBST | 5% milk in TBST |
| LAMP1 | Abcam ab25630 | rabbit | 1:10000 (western) 1:50 (IF) | ~130kDa | 5% milk in TBST | 5% milk in TBST |
| LAMP1 | MA5-29385 | rabbit | 1:1000 (western) 1:100 (IF) | ~130kDa | 5% milk in TBST | 5% milk in TBST |
| HA | CST C29F4 | rabbit | 1:1000 |  | 5% milk in TBST | 5% milk in TBST |
| Cathepsin C | SCBT sc-74590 | mouse | 1:1000 | ~25kDa | 5% milk in TBST | 5% milk in TBST |
| ATP5A | Abcam ab14748 | mouse | 1:1000 | ~60kDa | 5% milk in TBST | 5% milk in TBST |
| GM130 | Abcam ab52649 | rabbit | 1:1000 | ~130kDa | 5% milk in TBST | 5% milk in TBST |
| STAM1 | SCBT sc-133093 | mouse | 1:1000 | 60kDa | 5% milk in TBST | 5% milk in TBST |
| STAM2 | SCBT sc-365600 | mouse | 1:1000 | 60kDa | 5% milk in TBST | 5% milk in TBST |
| HGS | abcam ab155539 | rabbit | 1:1000 | ~110kDa | 5% milk in TBST | 5% milk in TBST |
| HGS | CST D7T5N | rabbit | 1:1000 | ~100kDa | 5% milk in TBST | 5% milk in TBST |
| TSG101 | CST E6V1X | rabbit | 1:1000 | ~44kDa | 5% milk in TBST | 5% milk in TBST |
| Sec61b | Abcam ab15576 | rabbit | 1:1000 | ~10kDa | 5% milk in TBST | 5% milk in TBST |
| Lamin A/C | Abcam ab108595 | rabbit | 1:1000 | Two bands ~74kDa | 5% milk in TBST | 5% milk in TBST |
| BiP | PA1-014A | rabbit | 1:1000 | ~78kDa | 5% milk in TBST | 5% milk in TBST |
| Ubiquitin | Sigma FK2 | mouse | 1:1000 |  | 5% milk in TBST | 5% milk in TBST |
| mNeonGreen | Chromtek 32F6 | mouse | 1:1000 | ~130kDa | 5% milk in TBST | 5% milk in TBST |
| Vinculin | SC SC-73614 | mouse | 1:1000 | 110kDa | 5% milk in TBST | 5% milk in TBST |
| Vinculin | abcam ab129002 | rabbit | 1:1000 | 110kDa | 5% milk in TBST | 5% milk in TBST |
| alpha-tubulin | abcam ab18251 | rabbit | 1:1000 | 50kDa | 5% milk in TBST | 5% milk in TBST |
| GAPDH | SC SC-47724 | mouse | 1:1000 | 35kDa | 5% milk in TBST | 5% milk in TBST |

